# Biological convergence of prognostic gene-expression signatures in intrahepatic cholangiocarcinoma

**DOI:** 10.64898/2026.12.09.771787

**Authors:** Wenbo Wang, Chenghai Zhang, Yu-nan Li, Yaohui Zhang, Yuanren Gao, Meng Liu, Bang Fang, Ying Li, Xia Ling, Hongjin Wu, Ping Wang

**Author notes:** Correspondence: Hongjin Wu and Ping Wang. These authors contributed equally to this work (Wenbo Wang, Chenghai Zhang).

## Abstract

**Background **& Aims**:** Several gene-expression signatures have been developed to predict survival in intrahepatic cholangiocarcinoma (iCCA), but it is unclear whether they provide distinct prognostic information. We compared published signatures and examined the biological features associated with their scores.

**Methods:** We evaluated 13 published signatures in a resected iCCA cohort (244 patients, 99 deaths) under a prespecified analysis **plan**, with clinical adjustment, multiple-testing correction, matched random gene sets and three external cohorts. Post hoc analyses examined genotype (238 sequenced patients), transcriptomic, proteomic and single-cell data, and a fourth external cohort (246 patients, 181 deaths).

**Results:** We identified four signatures that met the criteria: Sia (hazard ratio [HR] per standard deviation 1.91), Andersen (1.70), Buffa (1.65) and CIN70 (1.38). None of six immune- and stromal-content scores was significantly associated with survival. Sia and Andersen jointly added information beyond hypoxia and proliferation scores in two cohorts (both significant after Holm correction). Their shared residual component had HRs above 1 in all four external cohorts using frozen weights (largest cohort: HR 1.40, 95% CI 1.20-1.64). Scores were higher in KRAS-altered tumours (Cohen’s d +1.21) and lower with FGFR2 fusion (−0.93) or IDH1/2 alteration (−0.56). Adjustment for genotype weakened this association (p = 0.13), whereas each of the four signatures remained significant (p ≤0.001). Optimism-corrected C-index gains were 0.016-0.031, with all confidence intervals including zero.

**Conclusions:** Although the four signatures contain largely different genes, their prognostic information overlaps. The Sia and Andersen signatures also share a transcriptional component associated with tumour genotype. Whether adding these signatures to a clinical model improves risk discrimination remains uncertain.

**Graphical abstract:** 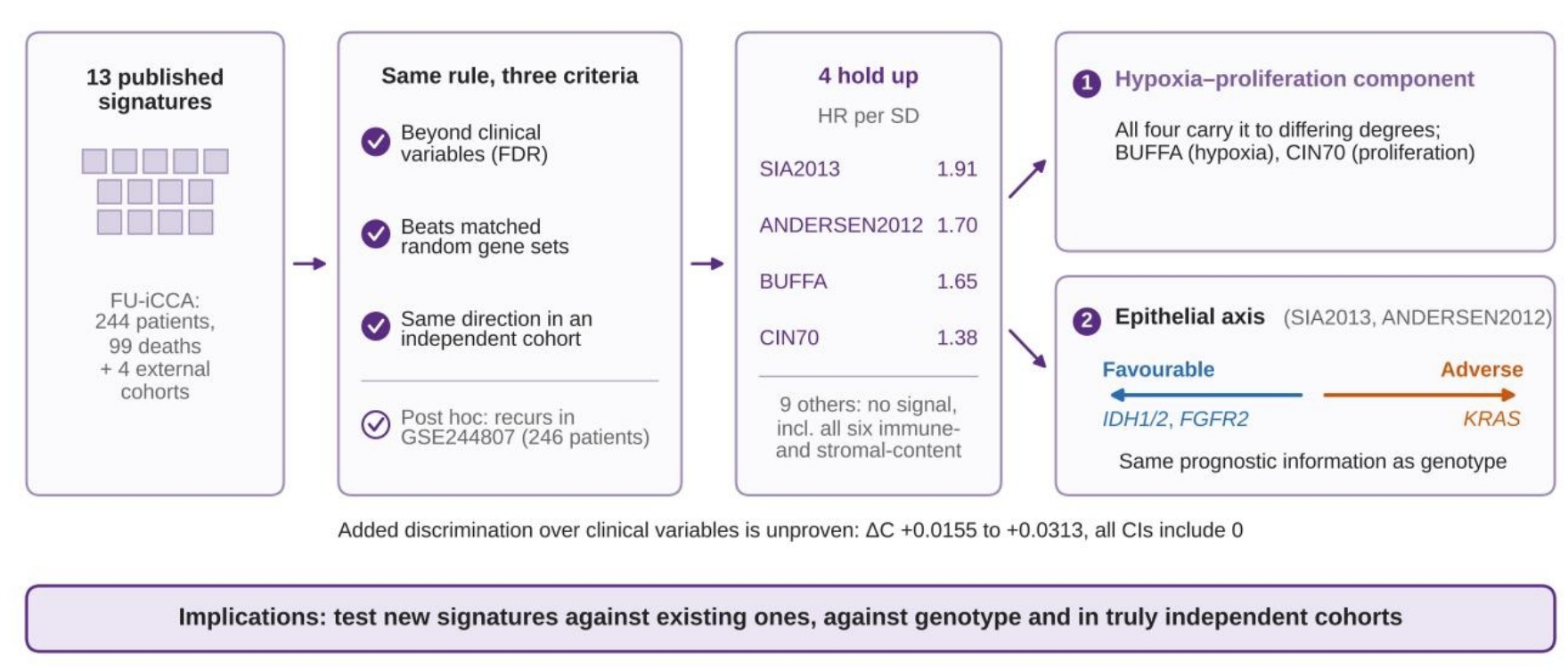

**Highlights:**

- Thirteen published iCCA prognostic signatures were benchmarked under one rule
- Four survived: Sia, Andersen, a hypoxia metagene and a proliferation score
- Immune- and stromal-content signatures showed no prognostic association
- Sia and Andersen share an axis aligned with KRAS versus IDH/FGFR2 genotype
- No signature yet adds demonstrable discrimination over clinical variables

**Impact and Implications:** Gene-expression signatures for predicting survival after iCCA resection are rarely compared directly. We found that four signatures met common criteria and that two shared expression patterns associated with KRAS, IDH1/2 and FGFR2 alterations. New markers should be assessed against existing signatures, genotype and clinical variables, especially because improved risk discrimination was not established.

## Introduction

Intrahepatic cholangiocarcinoma (iCCA) is an aggressive primary liver cancer [1]. Patients with apparently similar clinical characteristics can have different outcomes after resection, prompting efforts to identify molecular markers that provide additional prognostic information.

Numerous gene-expression signatures for iCCA and cholangiocarcinoma have appeared since the studies of Sia et al. [2] and Andersen et al. [3]. Differences in scoring, adjustment and patient populations make comparisons difficult, and public datasets are often re-used for derivation and evaluation. Venet et al. [4] showed in breast cancer that even random gene sets can be associated with survival through proliferation. It remains unclear whether published signatures reflect distinct or common features of tumour biology.

We compared 13 signatures in the FU-iCCA series of Dong et al. [5] (FU; 244 patients, 99 deaths) using a common scoring framework, clinical model, correction for multiple testing and matched random gene sets. We examined external cohorts, distinguishing derivation from independent data, and investigated the biology shared by supported signatures and their added prognostic discrimination.

## Materials and methods

### Study design and analysis record

We compared published gene-expression signatures for overall survival in iCCA using a common scoring framework and clinical model. The statistical analysis plan (SAP) was finalised before the benchmark and remained unchanged. Post hoc analyses are described separately. All tests were two-sided. We distinguish nominal from Benjamini–Hochberg (BH)-adjusted P values throughout.

The Ling SAMac signature had been tested in FU before the signature set was finalised. We retained it in the analysis, documented the prior test and included it in the BH correction (Supplementary Methods). No other signature had been scored against overall survival under this plan before it was finalised.

### Cohorts

The primary cohort was the FU-iCCA series of Dong et al. [5] (244 patients, 99 deaths; Supplementary Table S1). Clinical covariates were complete, and no imputation or exclusion of covariates was necessary. Overall survival was the endpoint in all cohorts. The median follow-up in FU, estimated by the reverse Kaplan–Meier method, was 32.4 months; median overall survival was 38.8 months. The starting point for overall survival was not available in the deposited data for any cohort.

Three external cohorts were analysed with reduced models: GSE107943 (Ahn et al. [6]; 30 tumours, 17 deaths), TCGA-CHOL (Farshidfar et al. [7]; 35 cases, 18 deaths; 29 intrahepatic, 4 hilar/perihilar and 2 distal tumours) and E-MTAB-6389 (Job et al. [8]; 76 cases, 51 deaths; 71 cholangiocarcinomas, 4 combined hepatocellular–cholangiocarcinomas and 1 mixed tumour). Models included the signature, stage where available, PANMAC and ESTIMATE stromal and immune scores (Supplementary Methods; Supplementary Tables S2 and S3).

We subsequently identified GSE244807, a single-centre iCCA cohort from Beaujon Hospital, Clichy, France [9], with FFPE bulk RNA sequencing (246 patients, 181 deaths; 109 surgical specimens and 137 biopsies). The search and planned analyses were documented before post hoc survival analysis.

### Signature family and provenance

Eligible signatures were published before the analysis plan was finalised in a peer-reviewed journal or as a curated database set (Supplementary Methods). For signatures obtained by data mining after 2020, we included at most one representative per biological theme. The 13 signatures were LING249 (Ling SAMac signature [10]), SIA2013 (Sia et al. [2]), ANDERSEN2012 (Andersen et al. [3]), GEP18 and IFNG6 (Ayers et al. [11]; GEP18 weights from Cristescu et al. [12]), CYT (Rooney et al. [13]), CK12 (Coppola et al. [14] and Messina et al. [15]), BUFFA (Buffa et al. [16] hypoxia metagene), CIN70 (Carter et al. [17]), ESTIMATE_IMMUNE and ESTIMATE_STROMAL (Yoshihara et al. [18]), IMM10 (Zhang et al. [19], trained on pooled TCGA-CHOL, GSE107943 and E-MTAB-6389) and FERRO3 (Yao et al. [20]). Three iCCA classifiers (Oishi, Jusakul and Martin-Serrano) did not meet the original eligibility criteria. Two further classifiers (Chaisaingmongkol and Nakamura) were assessed subsequently using the same criteria and were also excluded (Supplementary Table S4). No signatures were added after finalisation of the analysis plan.

### Scoring

We standardised log-scale gene expression within each cohort and averaged signed z-scores for signature genes present in the matrix. Risk genes were positive and protective genes negative, as documented in the frozen lists (Data and code availability). For ESTIMATE we used the original algorithm scores. For SIA2013 and ANDERSEN2012, we scored the published genes and directions rather than using the original class predictors. Published-formula sensitivity analyses are in Supplementary Table S6.

### Models and estimands

The clinical-only reference model in FU contained the clinical panel deposited by Dong et al.: TNM stage (a single ordinal term, imposing a linear log-hazard across stages; locked in the analysis plan; stage IV n = 13), log CA19-9, vascular invasion, adjuvant therapy and tumour diameter. The primary model for each signature added the signature score to these covariates (six terms; 99 events, approximately 16 events per term). The primary estimand was the signature’s incremental prognostic value over clinical covariates alone, quantified by the Cox proportional-hazards HR for overall survival per 1 SD of the score in the primary model, the likelihood-ratio test (LRT) of the primary model against the clinical-only reference, and the ΔC-index, the apparent Harrell C of the primary model minus that of the clinical-only model. The secondary model added three tumour-content covariates — a five-gene macrophage panel (PANMAC: CD68, LYZ, C1QA, C1QB, C1QC) and the ESTIMATE stromal and immune scores (nine terms); for the two ESTIMATE signatures it was the S−E variant, which omits the ESTIMATE terms so that a signature’s score is not its own covariate. For GSE244807 the model, specified in the analysis record, was the no-stage form of the reduced model: signature z-score + PANMAC z-score + ESTIMATE stromal z-score + ESTIMATE immune z-score; the two ESTIMATE signatures used the S−E analogue (signature z-score + PANMAC z-score).

Proportional hazards were assessed with Schoenfeld residuals for the signature term. If a signature violated proportional hazards (P < 0.05) in the primary model, its primary estimand switched to the restricted mean survival time (RMST) difference at τ = 3 years between score halves (high minus low; median split), and its RMST P value entered the BH family; direction and the matched-null comparison still used its Cox HR and z. RMST sensitivity analyses are in the Supplementary Methods.

### Multiplicity, matched nulls and proliferation

The primary family was the 13 primary-model tests in FU — the Wald P value of the signature term, or the RMST P value for a signature that failed proportional hazards — with Benjamini–Hochberg correction across this family only; all other fits are supportive, with nominal P values. For specificity, each signature was compared with 1,000 random gene sets matched on published set size and on the expression-decile profile of the signature’s genes, scored by the same rule and carried through the primary model; we report the percentile of the observed |z| in its matched-null distribution and the empirical two-sided P value. A sign-matched sensitivity analysis did not change tier assignment (Supplementary Methods). Survival models were fitted with lifelines 0.30.3 in Python; CAMERA used limma 3.66.0 in R 4.5.3, and copy-number inference used infercnvpy 0.6.1.

### Evidence tiers

We defined concordant direction as an external-cohort HR estimate on the same side of 1 as the corresponding FU primary-model HR. Tier 1 (supported) required all of: a BH-adjusted P < 0.05 in the FU primary model; a same-direction point estimate under the reduced model in at least one external cohort independent of the signature’s derivation; and an observed |z| beyond the 95th percentile of the signature’s matched null. Tier 2 (cohort-internal) required BH significance in FU with Tier 1’s external or null condition unmet; Tier 3 (nominal only), a nominal P < 0.05 in FU without BH significance; Tier 4 (null) was everything else. The word “supported” is used only for Tier 1. Under the null, with independent and symmetric estimates, the directional criterion has probability 7/8; Tier 1 therefore primarily reflects the FU evidence, with external direction serving as a consistency check.

### Post hoc analyses

#### Discrimination and redundancy

For each Tier-1 signature the apparent C-index was corrected for optimism by bootstrap (Harrell’s method [21]; 1,000 resamples; Supplementary Table S7); the correction does not account for the selection of four signatures from 13. Time-dependent AUC at 1 and 3 years (Uno’s inverse-probability-weighted estimator) was computed as a supporting measure (Supplementary Methods). Redundancy was assessed with a joint Cox model of the four Tier-1 signatures and the clinical covariates, and with 2-df block likelihood-ratio tests of {SIA2013, ANDERSEN2012} beyond {BUFFA, CIN70} and the reverse, in FU and GSE244807 (four tests, Holm-adjusted).

#### Subgroup and further adjustment

Dong proteomic subgroups (S1–S4; 201 of the 244 patients, 80 deaths) were taken from Dong et al.’s Supplementary Table S5 [5] after the benchmark was complete (Supplementary Tables S8, S9 and S10; Supplementary Figure S1), and each Tier-1 primary model was refitted with and without subgroup, with LRTs in both directions. Further adjustments were for the Winter hypoxia index [22], from the same group as the Buffa metagene (the planned meta-PCNA proliferation reference could not be fitted because its verbatim gene list was unavailable), ESTIMATE-derived purity, an extended clinical model and omission of adjuvant therapy (Supplementary Methods; Supplementary Table S11).

#### Additional external cohort

We identified GSE244807 after the analysis plan was finalised and documented its use before examining survival in this cohort. We tested the four Tier-1 signatures with Holm correction (Supplementary Table S12) and repeated the analysis in surgical specimens alone (109 patients, 70 deaths). These analyses did not affect the prespecified evidence tiers.

#### Shared component and genotype

To identify what SIA2013 and ANDERSEN2012 share beyond hypoxia and proliferation, each was residualised on BUFFA, CIN70 and the Winter index in FU, and the first principal component of the two residuals was taken (RC1). RC1 was transferred to the external cohorts with all FU coefficients and loadings frozen. Genes were ranked by correlation with RC1 in FU after removal of every SIA2013 and ANDERSEN2012 gene, and Hallmark [23] and Reactome gene sets were tested with CAMERA [24], which accounts for inter-gene correlation. Protein-level concordance used the Dong proteome (201 patients). Cell-type localisation used GSE138709 [25] (five iCCA patients; 32,879 cells), with malignant epithelium defined by inferred copy-number change. Genotype was taken from Dong et al.’s whole-exome calls (238 patients): KRAS and IDH1/2 alteration (at least one non-synonymous call) and FGFR2 fusion. The prognostic increment of RC1, of each Tier-1 signature and of the {SIA2013, ANDERSEN2012} block beyond clinical covariates and genotype was tested by LRT, in both directions where stated.

Post hoc analyses were exploratory. We documented them before computation except for an initial fit of SIA2013 with ANDERSEN2012 (Supplementary Methods). P values are nominal except for the two sets of Holm-corrected tests. The prespecified evidence tiers were unchanged.

## Results

We analysed 244 patients in FU (99 deaths), 30 in GSE107943 (17 deaths), 35 in TCGA-CHOL (18 deaths) and 76 in E-MTAB-6389 (51 deaths). Supplementary Figure S2 shows the cohort flow.

### Prognostic performance of the 13 signatures

#### Primary results and evidence tiers

We found that four of the 13 signatures met the Tier-1 criteria, whereas the remaining nine were assigned to Tier 4 (Table 1, Figure 1). None was classified as Tier 2 or 3. The four Tier-1 signatures exceeded the 95th percentile of their respective matched-null distributions; none of the Tier-4 signatures did (Figure 2A). When we added the Tier-1 signatures to the clinical model, the optimism-corrected gains in Harrell’s C-index ranged from +0.0155 to +0.0313, but all confidence intervals included zero (Figure 2B). The apparent time-dependent AUC increased from 0.814 to 0.822–0.839 at 1 year and from 0.806 to 0.818–0.838 at 3 years (Supplementary Methods).

**Figure 1.**
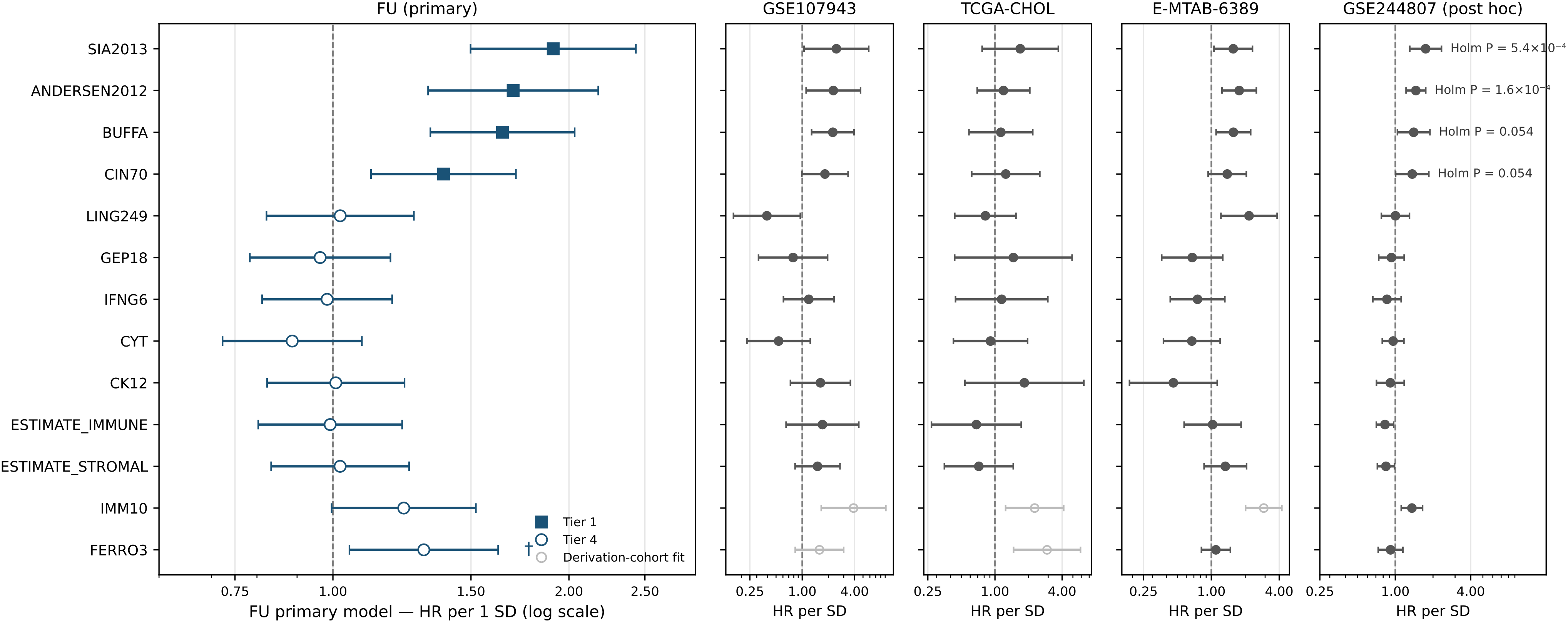
Forest plot of per-1-SD hazard ratios for the 13 signatures. The FU panel shows the primary model (signature + clinical covariates: TNM stage, log CA19-9, vascular invasion, adjuvant therapy and tumour diameter). Fits in a cohort that belongs to a signature’s derivation set are plotted as grey hollow circles (derivation-cohort fits) and never counted as validation. Error bars are 95% CIs on a log scale. In the FU panel, filled squares mark Tier 1 (supported) signatures and open circles Tier 4 signatures, as in the legend. The Holm P values printed in the GSE244807 panel are Holm-adjusted across the four Tier-1 signatures. † FERRO3 failed proportional hazards; its FU point is the demoted Cox HR (1.306), shown for scale only — its primary estimand is the RMST difference (Table 1).

**Figure 2.**
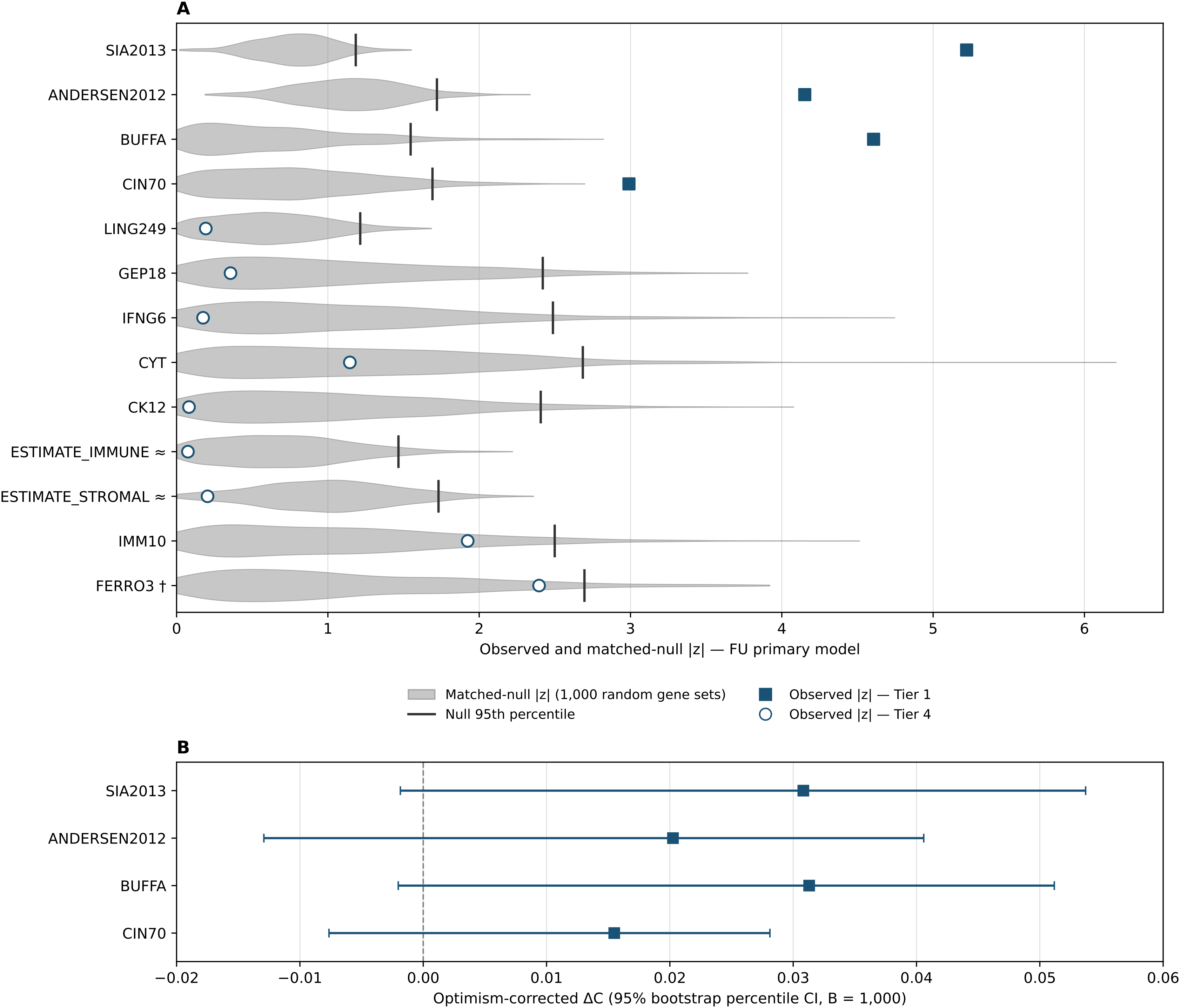
Specificity and added discrimination of the signatures in FU. (A) Observed |z| of each signature in the primary model (filled squares, Tier 1; open circles, Tier 4) against the |z| of 1,000 random gene sets matched on set size and expression-decile profile and carried through the same model (grey; vertical bar, null 95th percentile). ≈, ESTIMATE algorithm scores compared with z-mean null sets (approximate); †, FERRO3 is shown by its Cox z, although its primary estimand is the RMST difference. (B) Optimism-corrected gain in Harrell’s C over the clinical-only model (ΔC) for the four Tier-1 signatures, with 95% bootstrap percentile CIs (B = 1,000): SIA2013 +0.0308 (−0.0019 to +0.0537), ANDERSEN2012 +0.0203 (−0.0129 to +0.0406), BUFFA +0.0313 (−0.0020 to +0.0512) and CIN70 +0.0155 (−0.0076 to +0.0281); every interval includes zero.

#### External cohort analysis (GSE244807; post hoc)

We next tested the four Tier-1 signatures in GSE244807. All had HRs above 1 with nominal 95% CIs excluding 1. The associations remained significant after Holm correction for SIA2013 and ANDERSEN2012 (adjusted P = 5.4×10⁻⁴ and 1.6×10⁻⁴, respectively), but not for BUFFA or CIN70 (adjusted P = 0.054 for both).

When we restricted the analysis to surgical specimens (109 patients, 70 deaths), the estimates were similar or stronger (Supplementary Table S13). GSE244807 did not contain the clinical covariates used in FU; we could therefore assess whether the associations recurred but not whether they added to the clinical model.

#### Immune- and stromal-content signatures

We found no evidence that any of the six immune- and stromal-content scores (GEP18, IFNG6, CYT, CK12, ESTIMATE_IMMUNE or ESTIMATE_STROMAL) was associated with survival after clinical adjustment (all nominal P ≥ 0.25; Table 1; Tier 4). Their 95% CIs ranged collectively from approximately 0.72 to 1.25 per SD, excluding adverse effects as large as the smallest Tier-1 HR (CIN70, 1.384) but not smaller adverse or moderate protective associations. In GSE244807, the HRs for the two ESTIMATE scores were 0.827 and 0.842; when we analysed surgical specimens alone, they were 0.989 and 0.998, consistent with an effect of specimen composition.

#### Derivation-cohort fits and the proportional-hazards switch

We assigned IMM10 to Tier 4. Its HRs in the three cohorts used for derivation ranged from 2.268 to 3.891, compared with 1.231 in FU (95% CI 0.996–1.522; BH P = 0.141) and 1.357 in GSE244807 (95% CI 1.116–1.650; Supplementary Figure S3). FERRO3 was the only signature that failed the proportional-hazards test (P = 0.047). Using the prespecified RMST analysis, we obtained a difference of −46.5 days (bootstrap 95% CI −133 to +43; P = 0.321; BH P = 0.596; Tier 4). It would have been assigned to Tier 2 on the basis of its Cox P value (0.017), illustrating the sensitivity of its classification to this criterion.

**Table 1.**
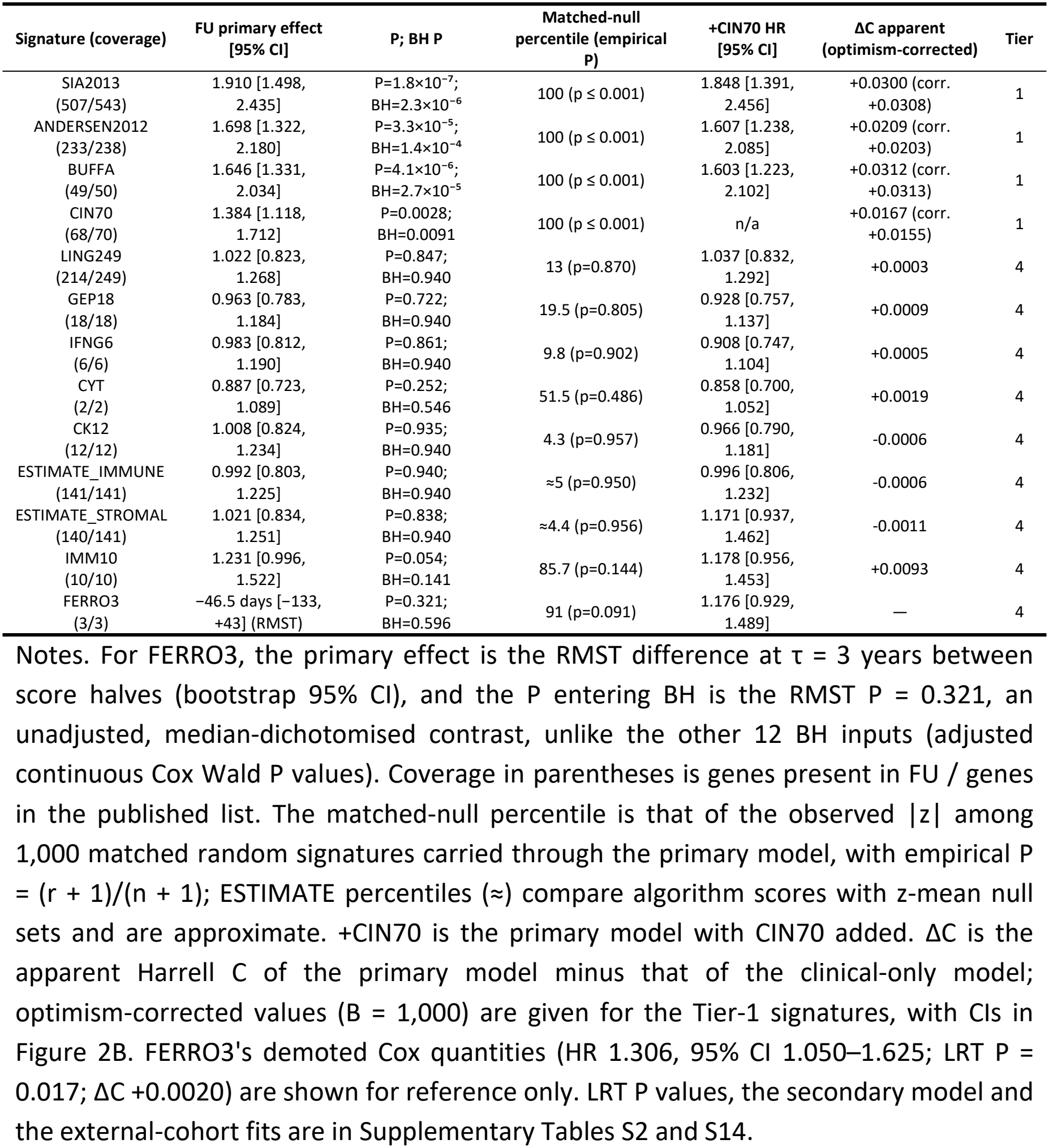
Main results of the signature benchmark. One line per signature. FU primary model: signature + TNM stage (ordinal) + log CA19-9 + vascular invasion + adjuvant therapy + tumour diameter.

#### Overlap in the prognostic information of the four signatures

We compared the gene lists and scores of the four Tier-1 signatures. Although few genes were shared (Jaccard indices 0.003–0.030; Figure 3B), the scores were correlated in FU (Figure 3A). However, matched random gene sets were also correlated (median pairwise ρ = 0.66), and none of the observed correlations exceeded the 95th percentile of its corresponding null distribution (Supplementary Tables S15–S17). When we included all four signatures and the clinical covariates in a Cox model, none of the signatures added significant information beyond the other three (LRT P = 0.059 for SIA2013, 0.236 for ANDERSEN2012, 0.185 for BUFFA and 0.911 for CIN70; Figure 3C). The first principal component of the four scores was associated with survival in FU (HR per SD 1.881; 95% CI 1.496–2.366), with an HR similar to that of SIA2013 alone (1.910).

**Figure 3.**
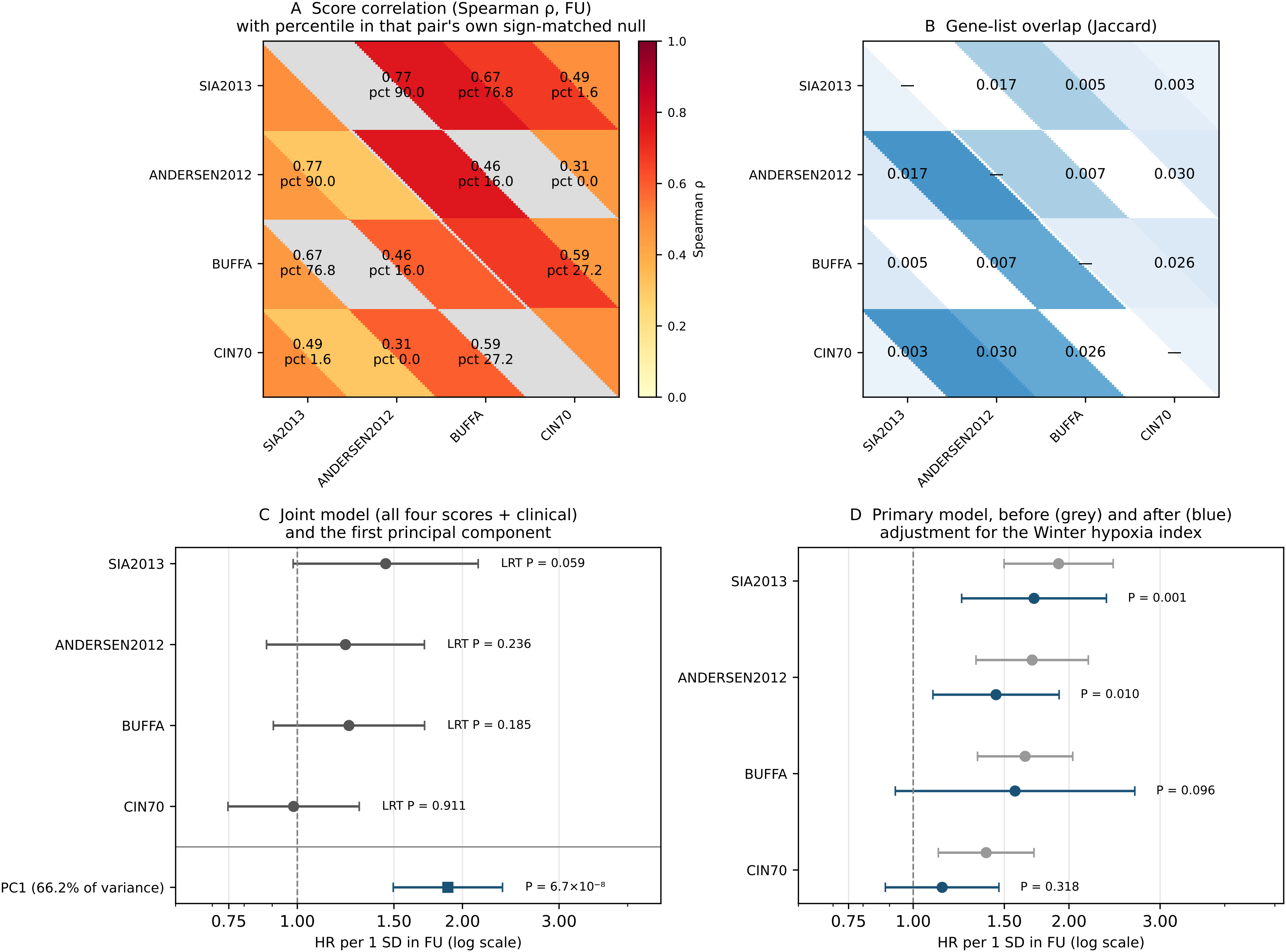
Overlapping prognostic information among the four Tier-1 signatures. (A) Pairwise Spearman correlations among the four Tier-1 scores in FU (n = 244), each annotated with its percentile (pct) in that pair’s own sign-matched random-set correlation null: no pair exceeds its own null’s 95th percentile; SIA2013–ANDERSEN2012 sits highest (percentile 90.0) and SIA2013–BUFFA next (percentile 76.8). (B) Pairwise Jaccard indices of the four published gene lists: the lists are almost disjoint (0.003– 0.030). (C) Joint model and first principal component: per-SD HRs of the four scores fitted together with the clinical covariates and of PC1 (66.2% of score variance; HR 1.881; an in-sample analytic summary, not a proposed instrument; post hoc). (D) Primary-model HRs per SD before (grey) and after (blue) adjustment for the Winter hypoxia index (post hoc; nominal P values annotated). Percentiles are ranks within each pair’s own sign-matched null distribution (250 families per pair); null medians for each pair are in Supplementary Table S16.

We then examined the extent to which hypoxia and proliferation might account for the overlap. After adjustment for the Winter hypoxia index (ρ with BUFFA = 0.882), neither BUFFA (HR 1.646 to 1.573; P = 0.096) nor CIN70 (1.384 to 1.137; P = 0.318) remained significant, whereas SIA2013 (1.910 to 1.712; P = 0.0011) and ANDERSEN2012 (1.698 to 1.446; P = 0.010) did. In FU and GSE244807, adding SIA2013 and ANDERSEN2012 to models containing BUFFA and CIN70 improved model fit (2-df LRT χ² = 10.46, P = 0.0053 and χ² = 17.89, P = 1.3×10⁻⁴, respectively; both significant after Holm correction). When we added BUFFA and CIN70 to models already containing SIA2013 and ANDERSEN2012, neither test was significant (P = 0.356 and 0.426; Supplementary Table S18). The result for the classical pair in GSE244807 was similar after adjustment for specimen type (P = 0.0013) and when restricted to surgical specimens (P = 0.011). Only the FU models included the clinical covariates.

#### Adjustment for the Dong S1–S4 proteomic subgroups (post hoc)

We also examined the proteomic subgroups defined by Dong et al. Among 201 patients with subgroup assignments (80 deaths), adjustment for the subgroup did not attenuate the Tier-1 associations. All four signatures added information to models containing both the clinical covariates and subgroup (LRT P ≤ 7.9×10⁻⁴).

In contrast to the prognostic differences reported by Dong et al., we did not observe a significant increment when the S1–S4 subgroups were added to the clinical model in this subset (3-df LRT P = 0.214). The sample and adjustment set differed from those in the original study; we cannot infer that the proteomic subgroups are equivalent or redundant.

#### Association of the shared residual component with tumour genotype (post hoc)

To investigate the information shared by SIA2013 and ANDERSEN2012 beyond the measured hypoxia and proliferation scores, we calculated the first principal component (RC1) of their residuals after adjustment for BUFFA, CIN70 and Winter. RC1 explained 82.2% of the standardised residual variance. In FU, adding RC1 to the clinical model with BUFFA and CIN70 improved fit (χ² = 10.65, 1 df, P = 0.0011; HR per SD 1.51, 95% CI 1.17– 1.94); adding both classical signatures thereafter did not significantly improve it further (P = 0.860). We used RC1 to characterise the shared component rather than as a new prognostic score (clinical-adjusted HR 1.33, 95% CI 1.04–1.69, vs. 1.910 for SIA2013). We applied the FU residualisation coefficients and loadings without refitting in four external cohorts. RC1* was associated with higher estimated hazards in all four (Figure 4B): GSE244807 HR 1.40 (1.20–1.64) after specimen-type adjustment and 1.40 (1.06–1.85) in surgical specimens alone; E-MTAB-6389 1.42 (1.04–1.94); GSE107943 1.68 (1.02–2.75); TCGA-CHOL 1.11 (0.65–1.90).

**Figure 4.**
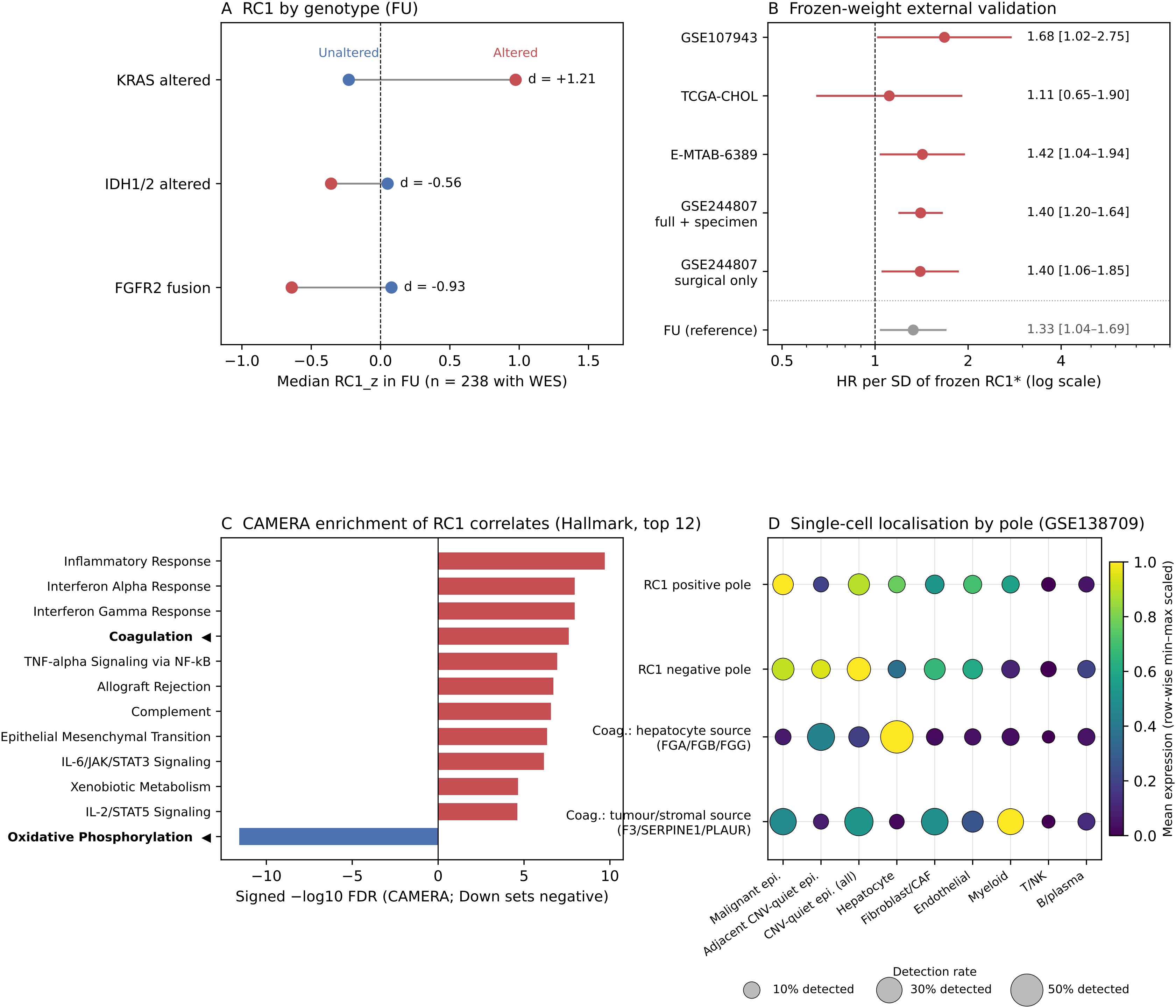
Genotype associations and biological features of the shared residual component (RC1; post hoc). (A) Median RC1_z score in FU tumours (n = 238 with whole-exome sequencing) with and without each alteration, with Cohen’s d (KRAS +1.21, IDH1/2 −0.56, FGFR2 fusion −0.93; nominal Mann–Whitney P = 2.9×10⁻¹⁰, 0.0043 and 4.4×10⁻⁵). (B) Hazard ratios per SD of RC1* transferred to each external cohort with weights frozen in FU (no refitting); the FU row (clinical covariates) is shown for reference. E-MTAB-6389 and GSE244807 may share patients. (C) CAMERA enrichment (MSigDB Hallmark) of genes correlated with RC1 in FU after removal of all SIA2013 and ANDERSEN2012 genes; signed −log10 FDR for the 12 sets with the smallest FDR (down-regulated sets negative). (D) Single-cell expression (GSE138709) of the two RC1 poles and of the hepatocyte-source (FGA/FGB/FGG) and tumour/stromal-source (F3/SERPINE1/PLAUR) coagulation sets; malignant epithelium was defined by inferred copy-number change (CNV-high; includes 37 cells from adjacent-tissue libraries). In panel D, dot colour shows each gene set’s mean expression scaled within its row (min–max across the nine cell groups), so colour is comparable within a row but not across rows; dot size shows the detection rate.

We next compared RC1 scores according to tumour genotype among 238 sequenced patients in FU (Figure 4A). Scores were higher in KRAS-altered tumours (Cohen’s d +1.21; nominal P = 2.9×10⁻¹⁰) and lower in tumours with FGFR2 fusions (d −0.93; P = 4.4×10⁻⁵) or IDH1/2 alterations (d −0.56; P = 0.0043). We observed a similar pattern for ANDERSEN2012 across all three alterations and for SIA2013 with KRAS and FGFR2, but not for BUFFA or CIN70 (Supplementary Table S19). Median RC1 scores differed across the Dong proteomic subgroups (S1 +0.61, S3 +0.33, S2 +0.14 and S4 −0.65; descriptive analysis).

We examined the pathways associated with RC1 after excluding genes in SIA2013 and ANDERSEN2012 and accounting for inter-gene correlations (Figure 4C). Oxidative phosphorylation showed the strongest negative association among the Hallmark sets (CAMERA FDR 2.7×10⁻¹²); respiratory electron transport and complex I ranked highest in Reactome, and expression of ciliary genes such as DNAH14 and MKKS was also negatively correlated. Positively associated pathways included inflammatory response (FDR 2.0×10⁻¹⁰), coagulation (FDR 2.5×10⁻⁸), complement (FDR 2.7×10⁻⁷) and KRAS signalling (FDR 2.24×10⁻⁴). Among genes most strongly positively associated with RC1 were epithelial secretory and glycosylation genes (MGAT3, AGR2, SLC44A4 and STEAP1). In the proteomic data from the same cohort, we found a correlation of r = 0.792 between RC1 and a corresponding protein score (Supplementary Table S20).

We used single-cell data from five patients (GSE138709; 32,879 cells; Figure 4D and Supplementary Table S21) to examine the cellular distribution of these expression patterns. The genes positively associated with RC1 had the highest mean expression in malignant epithelium defined by inferred copy-number changes (0.196 vs. 0.119 in copy-number-quiet epithelium from adjacent tissue). The difference was smaller when all copy-number-quiet epithelial cells were considered (0.185); most were from tumour libraries. The genes negatively associated with RC1 were characteristic of differentiated cholangiocytes and were expressed at similar levels in malignant and adjacent epithelium (0.210 and 0.213). Their lower expression in bulk tumours with high RC1 may reflect epithelial state or tissue composition. We also found that coagulation-related genes had different cellular distributions: FGA, FGB and FGG were associated with hepatocytes, whereas F3, SERPINE1 and PLAUR were expressed in malignant epithelium, fibroblasts and myeloid cells.

#### Prognostic associations after genotype adjustment (post hoc)

We assessed whether RC1 added prognostic information to a model containing clinical covariates and KRAS, IDH1/2 and FGFR2 alterations among the 238 sequenced patients (95 deaths). The association was no longer significant (LRT χ² = 2.251, 1 df, P = 0.13; HR 1.257, 95% CI 0.932–1.694), with a 26.0% reduction in the log-HR. Nor did genotype add significant information to a model already containing RC1 (3-df LRT P = 0.578). When we restricted the analysis to 131 patients without any of the three alterations (45 deaths), the RC1 HR was 1.443 (95% CI 0.954–2.182; descriptive analysis).

In contrast, when we adjusted for clinical covariates and genotype, all four Tier-1 signatures retained significant associations, with little attenuation (−8.8% to 6.4%): SIA2013 HR 1.933 (P = 9.9×10⁻⁷), ANDERSEN2012 1.749 (P = 3.7×10⁻⁴), BUFFA 1.629 (P = 9.7×10⁻⁶) and CIN70 1.443 (P = 0.0010). Adding genotype to these models did not significantly improve fit (P ≥ 0.075; Supplementary Table S22). SIA2013 and ANDERSEN2012 jointly improved fit beyond genotype, BUFFA and CIN70 (2-df LRT χ² = 6.923, P = 0.031); neither did so individually (P = 0.056 and 0.399), and there were only 7.9 events per term in the model. These estimates suggest that the measured hypoxia, proliferation and genotype variables do not fully account for the associations of the classical signatures.

## Discussion

### Principal findings

Four of 13 signatures met our prespecified criteria. Despite little gene-list overlap, these signatures carried overlapping prognostic information. SIA2013 and ANDERSEN2012 also added information beyond the measured hypoxia and proliferation scores, and their shared residual component was associated with tumour genotype.

### Biological convergence of the classical signatures

Sia et al. [2] described the proliferation class of iCCA. We found that the expression patterns shared by SIA2013 and ANDERSEN2012 extended beyond the measured hypoxia and proliferation scores. Higher RC1 scores were associated with KRAS alteration and higher expression of genes related to secretion, glycosylation, inflammation and coagulation. Lower scores were associated with IDH1/2 alterations, FGFR2 fusions, mitochondrial respiration and ciliary genes, consistent with the mitochondrial profile of IDH-mutant cholangiocarcinoma [7] and molecular features of large- and small-duct iCCA [1]. Thus, these classical signatures partly reflect established differences in tumour biology. Proteomic and single-cell analyses identify associated expression patterns but cannot distinguish epithelial state from tissue composition.

### Relationship to tumour genotype

Molecular profiling increasingly informs management of advanced iCCA. Genotype adjustment reduced the log-HR of RC1 by 26%, but with 95 events we could not determine whether RC1 and genotype provide independent information. The full signatures remained associated with survival after genotype adjustment, and the classical pair improved model fit nominally after further adjustment for hypoxia and proliferation scores. RC1 should be examined within large- and small-duct tumours and in an independent cohort with histological and molecular annotation.

### Derivation-cohort inflation

IMM10 illustrates the difficulty of evaluating signatures in their derivation datasets. Its HRs were larger in all three training cohorts than in FU or GSE244807. Derivation and independent evaluation should be distinguished when comparing signatures.

### Immune and stromal signatures

Our findings for the immune- and stromal-content signatures should be interpreted in the context of resected iCCA. Distinct immune microenvironments have been reported [8], and the addition of checkpoint blockade has improved survival in trials of advanced biliary tract cancer [26,27]. We did not find significant survival associations for the six scores after clinical adjustment in FU. This analysis does not establish whether these scores predict a response to immunotherapy.

### Implications for prognostic models

Although SIA2013 had a clinical-adjusted HR near 1.9 per SD, the optimism-corrected C-index gains for all four signatures were small (+0.016 to +0.031), and all confidence intervals included zero (Figure 2B). Estimates may be optimistic because bootstrap correction did not repeat signature selection in FU. Incremental discrimination should be evaluated in independent cohorts with clinical and genomic data before clinical use.

### Limitations

Several aspects of the study limit our interpretation. The requirement for an external point estimate in the same direction in at least one cohort is readily met (null probability 7/8 under independence and symmetry), so the tiers mainly reflect evidence in FU. The initial three external cohorts were small (17–51 deaths) and used different profiling platforms. We did not pool their data, and possible patient overlap between E-MTAB-6389 and GSE244807 prevented us from treating them as independent confirmations. The benchmark is also subject to publication bias and principally evaluates gene content rather than the original scoring instruments. We could not include meta-PCNA, and the lack of a significant increment among correlated signatures does not demonstrate redundancy. Clinical models did not include resection margin, performance status, liver function or the adjuvant regimen. Adjuvant therapy was recorded after baseline, introducing potential indication and immortal-time bias; its term violated proportional hazards in all 13 primary models (P < 0.05). Excluding it did not materially alter the Tier-1 estimates (Supplementary Table S11).

Our main findings were derived from a single surgical cohort with previously reported prognostic structure and a median follow-up of 32.4 months (median overall survival 38.8 months). The RC1 and genotype analyses were exploratory. RC1 was derived from signatures selected on the basis of survival in FU, and residualisation on the available reference scores does not establish that the underlying biological processes are independent. We lacked external genotype data of adequate size (TCGA-CHOL comparisons were descriptive) and individual histological subtype labels; genotype frequencies may also differ between populations. The protein data were from the same cohort, and the single-cell analysis involved only five patients. Inferred copy-number changes identified a minority of tumour-library epithelial cells as malignant, and some coagulation genes were expressed predominantly by hepatocytes. External scores were standardised within each cohort, precluding direct use as fixed individual-level predictors. GSE244807 lacked the full clinical adjustment panel and detailed treatment data.

## Conclusions

Published iCCA signatures with different gene lists can carry overlapping prognostic information. Sia and Andersen shared a genotype-associated transcriptional component after adjustment for the hypoxia and proliferation scores. New signatures should be compared with existing markers, clinical variables and genotype and assessed for incremental discrimination in independent cohorts.

## Abbreviations

AUC: area under the curve
BH: Benjamini–Hochberg
CA19-9: carbohydrate antigen 19-9
CI: confidence interval
CNV: copy-number variation
FDR: false discovery rate
FFPE: formalin-fixed paraffin-embedded
HR: hazard ratio
iCCA: intrahepatic cholangiocarcinoma
LRT: likelihood-ratio test
PC1: first principal component
RC1: first principal component of the SIA2013 and ANDERSEN2012 residuals
RMST: restricted mean survival time
SAP: statistical analysis plan
SD: standard deviation
TNM: tumour–node–metastasis
WES: whole-exome sequencing
ΔC: difference in Harrell’s C-index

## Ethics statement

This study re-analysed de-identified data deposited by the original studies, which obtained ethics approval and informed consent as reported in their publications. No new patient contact or ethics approval was required.

## Clinical trial registration

Not applicable

## Authors’ contributions

HJW and PW conceived the study. HJW, PW, WW and CZ developed the methodology, performed the software implementation and formal analysis, and drafted the manuscript. WW, CZ, YnL, YZ, YG, ML, BF, YL and XL collected and summarized online data. HJW and PW secured funding and revised the manuscript. All authors read and approved the final version of the manuscript.

## Data and code availability

The FU-iCCA data, including the whole-exome calls and the proteome, are those of Dong et al. [5]. External cohorts are public: GEO GSE107943, GSE244807 and GSE138709; TCGA-CHOL; ArrayExpress E-MTAB-6389.

## Acknowledgments

The authors are grateful to Dr. Juehua Yu for his support regarding the data analysis.

## Declaration of AI and AI-assisted technologies in the writing process

ChatGPT was used to assist with manuscript structure and language editing. [Authors to review and confirm this declaration and disclose any other relevant AI use before submission; authors retain responsibility for the article.

## Supplementary materials

- Supplementary Methods, Tables S1–S22, Figures S1–S3 and REMARK checklist are provided in the accompanying Supplementary Information.

### Supplementary Methods

Data routes and processing by cohort (including the GSE107943 provenance note); coverage rule; full prior-looks statement for the Ling signature; E-MTAB-6389 / GSE244807 overlap audit; post hoc registration records; family eligibility criteria (locked SAP §3.1, verbatim) with the LING249 exception and the classifier screening table; matched-null construction and RMST fallback; RMST and sign-matched sensitivity details; RC1 construction and frozen transfer, CAMERA, copy-number inference and genotype definitions; extended methods detail.

### Supplementary Figures

- Supplementary Figure S1. Boxplots of the four Tier-1 signature scores by Dong S1–S4 subgroup (descriptive).
- Supplementary Figure S2. Cohort flow: deposited data to analysis sets for the five cohorts.
- Supplementary Figure S3. Derivation-cohort and independent fits for IMM10 and FERRO3, the two signatures with derivation overlap.

### Supplementary Tables

- Supplementary Table S1. Baseline characteristics of the FU cohort (244 patients, 99 deaths).
- Supplementary Table S2. Per-cohort fit table: every signature × cohort fit, with genes present/total, HRs, confidence intervals and nominal P values.
- Supplementary Table S3. TCGA-CHOL iCCA-annotated subset fits (n = 29, 15 deaths) for the four Tier-1 signatures, with the full-TCGA and FU primary HRs for direction comparison.
- Supplementary Table S4. Classifier screening table: five published iCCA classifiers not in the locked family — three excluded at lock under the locked plan (Oishi; Jusakul; Martin-Serrano) and two assessed after the lock under the original eligibility criteria (Chaisaingmongkol; Nakamura).
- Supplementary Table S5. Sign counts of the SIA2013 and ANDERSEN2012 frozen lists (risk vs protective genes), with the 184 SIA2013 protective genes listed verbatim from the frozen list.
- Supplementary Table S6. Published-formula and geometric-mean sensitivity fits (FU): GEP18, FERRO3, CYT and IMM10 under their published scoring, beside the common-rule z-mean fits.
- Supplementary Table S7. Optimism rerun at B = 1,000 (Harrell bootstrap): apparent and corrected C-indices, and corrected ΔC with 95% percentile bootstrap confidence intervals for the clinical model and the four Tier-1 signature models.
- Supplementary Table S8. Patients without a Dong S1–S4 assignment (n = 43) versus assigned patients (n = 201): stage distribution, log CA19-9 and event rate.
- Supplementary Table S9. Tier-1 signature scores by Dong S1–S4 subgroup (n, median, IQR, range) with Kruskal–Wallis statistics (descriptive).
- Supplementary Table S10. Dong S1–S4 subgroup membership by TNM stage and log CA19-9 (201 patients): cross-tabulation.
- Supplementary Table S11. P′ sensitivity and extended clinical model: extended clinical model for the four Tier-1 signatures and sensitivity analysis omitting adjuvant therapy for all 13 signatures.
- Supplementary Table S12. GSE244807 post hoc consistency layer: all 13 signatures under the reduced model (Tier-1 signatures with Holm-adjusted P; the remaining nine descriptive only).
- Supplementary Table S13. GSE244807 surgical-specimens-only sensitivity (109 patients, 70 deaths).
- Supplementary Table S14. Full benchmark tables: complete FU results (including LRT P values and the secondary model), external-cohort fits with derivation annotations, and matched-null and proliferation annotations.
- Supplementary Table S15. Pairwise Spearman correlation matrix among the four Tier-1 primary scores in FU (n = 244) — the values plotted in Figure 3A.
- Supplementary Table S16. Sign-matched random-set correlation null (250 disjoint size-, expression- and sign-matched families) with the Tier-1 correlations’ percentiles, incidentally significant null sets’ correlations split by the direction of each set’s own association, and the Tier-1 correlation matrices in the four external cohorts.
- Supplementary Table S17. Dimensionality and adjustment analyses: principal-component analysis of the four Tier-1 scores (with per-cohort sign-matched random-family null percentiles), the joint model, Winter hypoxia adjustment, and purity/hepatocyte adjustment.
- Supplementary Table S18. Joint models of the four Tier-1 signatures and block likelihood-ratio tests in FU and GSE244807 (post hoc): joint hazard ratios, 95% confidence intervals and variance inflation factors for each signature, and 2-df block likelihood-ratio tests of {SIA2013, ANDERSEN2012} beyond {BUFFA, CIN70} and the reverse; 1-df beyond-pair tests; and GSE244807 specimen-adjusted and surgical-only joint models.
- Supplementary Table S19. Genotype stratification (KRAS, IDH1/2, FGFR2 fusion) of RC1 and the four Tier-1 scores in the 238 sequenced FU patients (descriptive).
- Supplementary Table S20. RC1 construction and frozen transfer coefficients, CAMERA enrichment (Hallmark and Reactome) and protein-level concordance.
- Supplementary Table S21. Single-cell readouts by cell group in GSE138709, including copy-number classification and the coagulation source split.
- Supplementary Table S22. Prognostic increment beyond clinical covariates and genotype: RC1, each Tier-1 signature and the {SIA2013, ANDERSEN2012} block, in both directions, with the triple-negative subgroup and the descriptive TCGA-CHOL comparison.

