## Supplementary Materials for "Biological convergence of prognostic gene-expression signatures in intrahepatic cholangiocarcinoma"

### Supplementary Figures

#### Supplementary Figure S1. Boxplots of the four Tier-1 signature scores by Dong S1–S4 subgroup (descriptive)

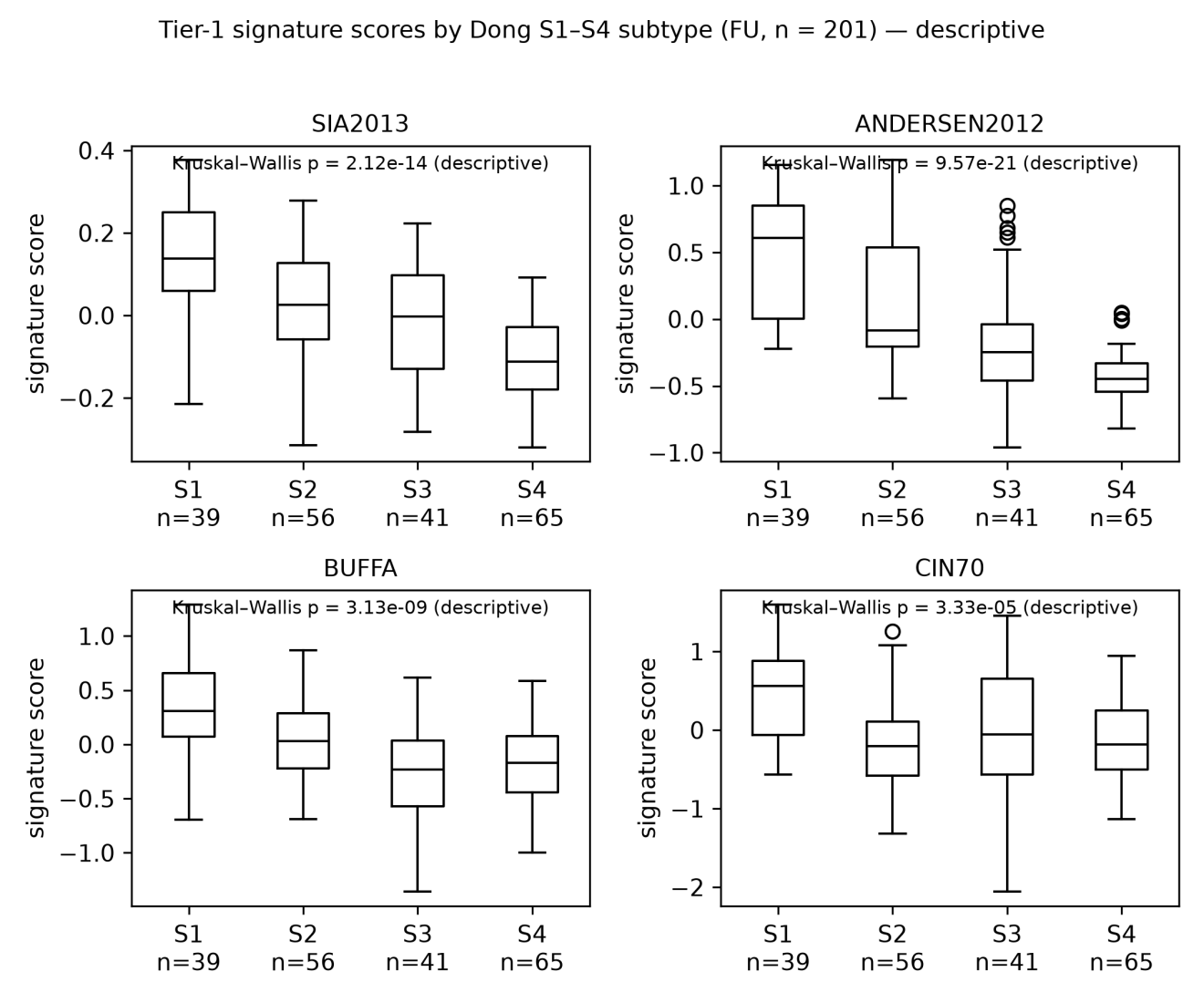

Supplementary Figure S1. Boxplots of the four Tier-1 signature scores by Dong S1–S4 subgroup (descriptive).

#### Supplementary Figure S2. Cohort flow: deposited data to analysis sets for the five cohorts

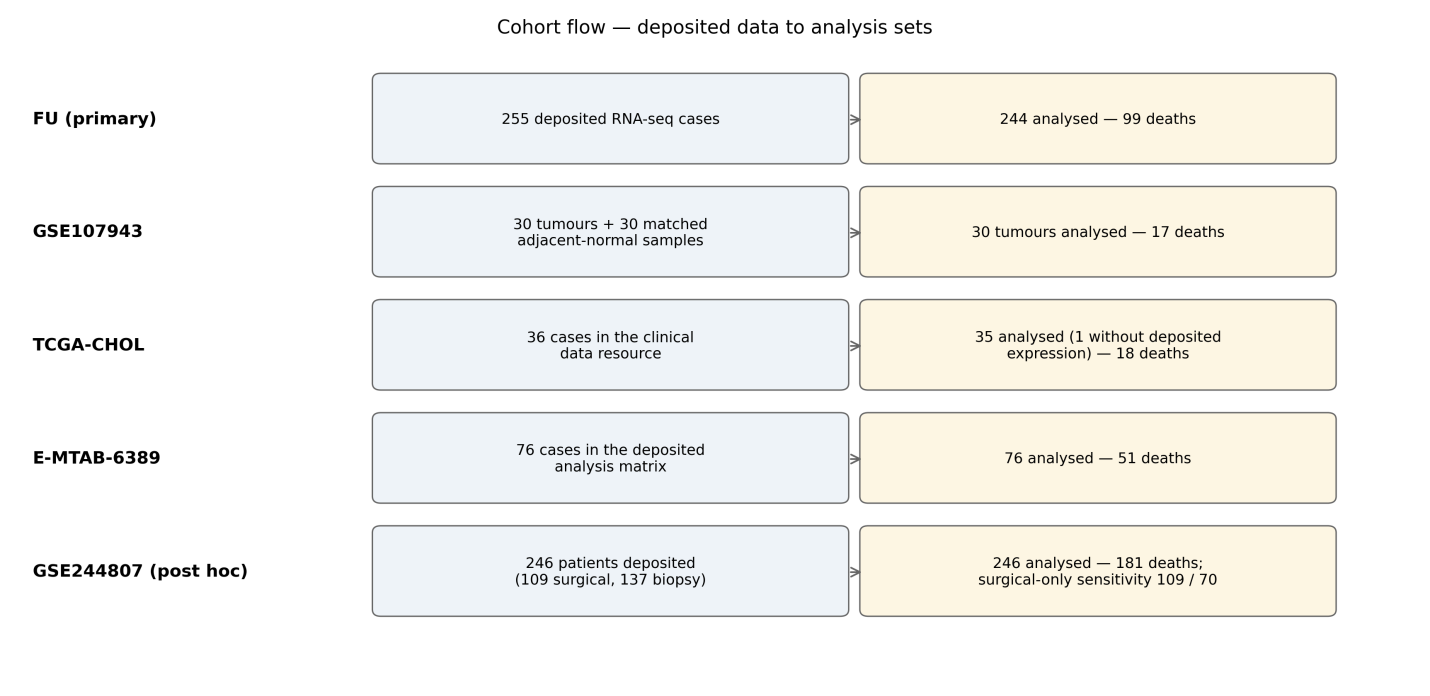

Supplementary Figure S2. Cohort flow: deposited data to analysis sets for the five cohorts.

Deposited data to analysis sets for the five cohorts: (FU 255 deposited RNA-seq cases → 244 analysed, 99 deaths; GSE107943 30 tumours → 30 analysed, 17 deaths; TCGA-CHOL 36 clinical-resource cases → 35 analysed, 18 deaths; E-MTAB-6389 76 → 76 analysed, 51 deaths; GSE244807 246 → 246 analysed, 181 deaths, with the surgical-only subset 109 patients, 70 deaths).

#### Supplementary Figure S3. Derivation-cohort and independent fits for IMM10 and FERRO3, the two signatures with derivation overlap

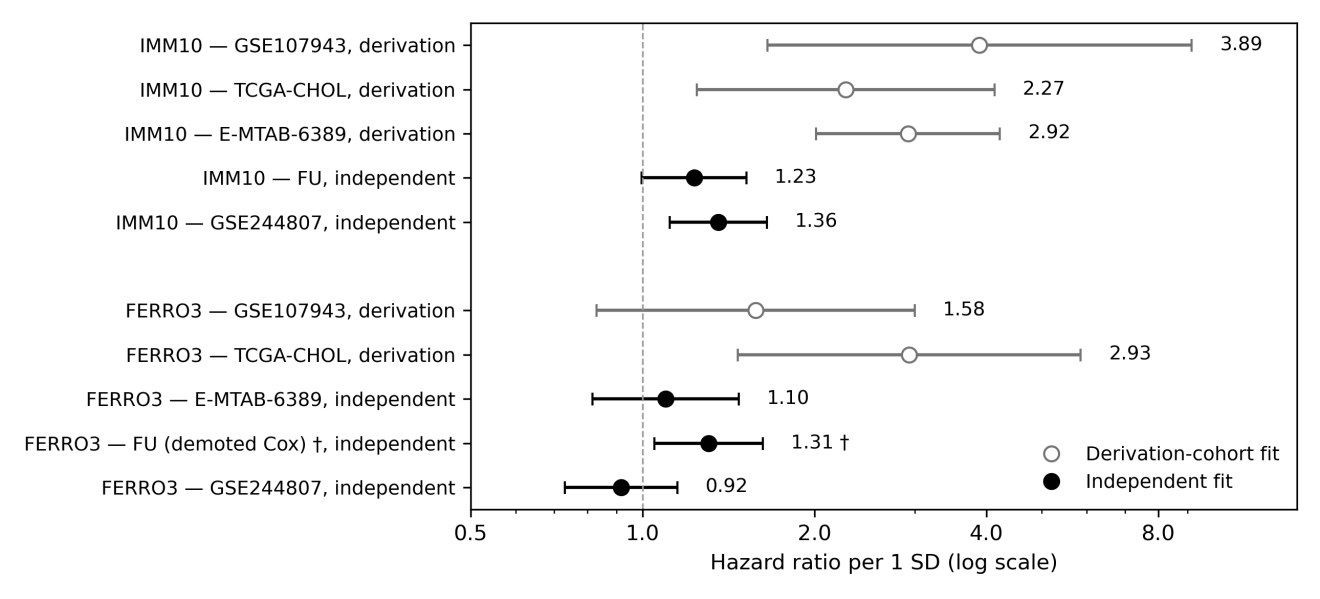

Supplementary Figure S3. Derivation-cohort and independent fits for the two signatures with derivation overlap. Per-1-SD hazard ratios are plotted by cohort: grey hollow markers are derivation-cohort fits and solid markers are independent fits. † For FERRO3 in FU the plotted point is the secondary Cox HR (1.306); FERRO3's primary estimand in FU is the RMST difference at 3 years (Table 1), and the Cox value is shown only to place FU on the same scale as the other cohorts. IMM10's GSE244807 estimate was 1.286 in surgical specimens only and 1.175 with a specimen-type term added; FERRO3's was 1.061 in surgical specimens only and 0.826 with a specimen-type term, so the direction of FERRO3's association in GSE244807 depended on specimen handling.

#### Supplementary Tables

#### Supplementary Table S1. Baseline characteristics of the FU cohort

Computed from the benchmark analysis set (n = 244; 99 deaths). Extended-field counts are from the deposited clinical fields as inventoried before the post hoc fits (initial inventory; zero missingness in the 244).

| **Characteristic** | **Value** |
| --- | --- |
| Patients | 244 |
| Deaths | 99 (40.6%) |
| Age, years, median [IQR] | 61 [53, 69] |
| Sex, male | 138 (56.6%) |
| Sex, female | 106 (43.4%) |
| Observation time, days, median [IQR] | 624 [414, 1031] |
| TNM stage (ordinal) 1 | 78 (32.0%) |
| TNM stage (ordinal) 2 | 76 (31.1%) |
| TNM stage (ordinal) 3 | 77 (31.6%) |
| TNM stage (ordinal) 4 | 13 (5.3%) |
| Log CA19-9, median [IQR] | 3.83 [2.84, 5.45] |
| Vascular invasion | 103 (42.2%) |
| Adjuvant therapy | 80 (32.8%) |
| Tumour diameter, cm, median [IQR] | 5.5 [4.0, 7.5] |
| Intrahepatic metastasis (deposited multifocality field) | 83 (34.0%) |
| Regional lymph-node metastasis | 50 (20.5%) |
| HBsAg positive | 65 (26.6%) |
| Liver cirrhosis | 22 (9.0%) |

Resection margin and a tumour-number count do not exist in the deposited data.

#### Supplementary Table S2. Per-cohort fits for all 13 signatures in GSE107943, TCGA-CHOL and E-MTAB-6389 (the FU primary fits are Table 1 of the main text)

| **Signature** | **Cohort** | **Genes present / total** | **HR [95% CI]** | **P** | **n** | **Events** |
| --- | --- | --- | --- | --- | --- | --- |
| LING249 | GSE107943 | 224/249 | 0.392 [0.162, 0.951] | 0.038 | 30 | 17 |
| SIA2013 | GSE107943 | 512/543 | 2.471 [1.050, 5.815] | 0.038 | 30 | 17 |
| ANDERSEN2012 | GSE107943 | 234/238 | 2.280 [1.109, 4.686] | 0.025 | 30 | 17 |
| GEP18 | GSE107943 | 18/18 | 0.784 [0.314, 1.958] | 0.603 | 30 | 17 |
| IFNG6 | GSE107943 | 6/6 | 1.189 [0.608, 2.325] | 0.613 | 30 | 17 |
| CYT | GSE107943 | 2/2 | 0.535 [0.231, 1.238] | 0.144 | 30 | 17 |
| CK12 | GSE107943 | 12/12 | 1.619 [0.732, 3.583] | 0.234 | 30 | 17 |
| BUFFA | GSE107943 | 49/50 | 2.248 [1.281, 3.944] | 0.005 | 30 | 17 |
| CIN70 | GSE107943 | 68/70 | 1.825 [0.989, 3.369] | 0.054 | 30 | 17 |
| ESTIMATE_IMMUNE | GSE107943 | 141/141 | 1.708 [0.652, 4.470] | 0.276 | 30 | 17 |
| ESTIMATE_STROMAL | GSE107943 | 139/141 | 1.500 [0.827, 2.719] | 0.182 | 30 | 17 |
| IMM10 | GSE107943 | 10/10 | 3.891 [1.655, 9.152] | 0.002 | 30 | 17 |
| FERRO3 | GSE107943 | 3/3 | 1.578 [0.831, 2.997] | 0.163 | 30 | 17 |
| LING249 | TCGA-CHOL | 245/249 | 0.820 [0.436, 1.543] | 0.538 | 35 | 18 |
| SIA2013 | TCGA-CHOL | 493/543 | 1.685 [0.767, 3.701] | 0.194 | 35 | 18 |
| ANDERSEN2012 | TCGA-CHOL | 229/238 | 1.193 [0.693, 2.053] | 0.524 | 35 | 18 |
| GEP18 | TCGA-CHOL | 18/18 | 1.462 [0.435, 4.914] | 0.539 | 35 | 18 |
| IFNG6 | TCGA-CHOL | 6/6 | 1.148 [0.443, 2.978] | 0.776 | 35 | 18 |
| CYT | TCGA-CHOL | 2/2 | 0.912 [0.424, 1.961] | 0.814 | 35 | 18 |
| CK12 | TCGA-CHOL | 12/12 | 1.835 [0.537, 6.267] | 0.333 | 35 | 18 |
| BUFFA | TCGA-CHOL | 50/50 | 1.129 [0.585, 2.182] | 0.717 | 35 | 18 |
| CIN70 | TCGA-CHOL | 65/70 | 1.249 [0.618, 2.525] | 0.535 | 35 | 18 |
| ESTIMATE_IMMUNE | TCGA-CHOL | 140/141 | 0.681 [0.269, 1.720] | 0.416 | 35 | 18 |
| ESTIMATE_STROMAL | TCGA-CHOL | 136/141 | 0.716 [0.352, 1.459] | 0.358 | 35 | 18 |
| IMM10 | TCGA-CHOL | 10/10 | 2.268 [1.245, 4.132] | 0.007 | 35 | 18 |
| FERRO3 | TCGA-CHOL | 3/3 | 2.931 [1.468, 5.850] | 0.002 | 35 | 18 |
| LING249 | E-MTAB-6389 | 202/249 | 2.161 [1.217, 3.835] | 0.008 | 76 | 51 |
| SIA2013 | E-MTAB-6389 | 483/543 | 1.565 [1.056, 2.318] | 0.026 | 76 | 51 |
| ANDERSEN2012 | E-MTAB-6389 | 226/238 | 1.766 [1.244, 2.508] | 0.001 | 76 | 51 |
| GEP18 | E-MTAB-6389 | 16/18 | 0.677 [0.363, 1.263] | 0.220 | 76 | 51 |
| IFNG6 | E-MTAB-6389 | 6/6 | 0.755 [0.432, 1.318] | 0.323 | 76 | 51 |
| CYT | E-MTAB-6389 | 2/2 | 0.671 [0.376, 1.198] | 0.177 | 76 | 51 |
| CK12 | E-MTAB-6389 | 12/12 | 0.460 [0.188, 1.128] | 0.090 | 76 | 51 |
| BUFFA | E-MTAB-6389 | 44/50 | 1.569 [1.102, 2.233] | 0.012 | 76 | 51 |
| CIN70 | E-MTAB-6389 | 64/70 | 1.384 [0.937, 2.044] | 0.103 | 76 | 51 |
| ESTIMATE_IMMUNE | E-MTAB-6389 | 138/141 | 1.027 [0.574, 1.837] | 0.929 | 76 | 51 |
| ESTIMATE_STROMAL | E-MTAB-6389 | 136/141 | 1.331 [0.863, 2.055] | 0.196 | 76 | 51 |
| IMM10 | E-MTAB-6389 | 10/10 | 2.916 [2.013, 4.224] | 1.5×10⁻⁸ | 76 | 51 |
| FERRO3 | E-MTAB-6389 | 2/3 | 1.098 [0.817, 1.476] | 0.536 | 76 | 51 |

#### Supplementary Table S3. TCGA-CHOL subset analysis: Tier-1 fits in the iCCA-annotated subset with deposited stage (n = 29, 15 deaths) beside the full-cohort TCGA-CHOL fits and the FU primary fits

| **Signature** | **Subset HR [95% CI]** | **P** | **Full-cohort TCGA-CHOL HR** | **FU primary HR** | **Direction matches full TCGA-CHOL** | **Direction matches FU primary** |
| --- | --- | --- | --- | --- | --- | --- |
| SIA2013 | 1.816 [0.845, 3.900] | 0.126 | 1.685 | 1.910 | yes | yes |
| ANDERSEN2012 | 1.879 [0.930, 3.795] | 0.079 | 1.193 | 1.698 | yes | yes |
| BUFFA | 1.139 [0.588, 2.206] | 0.700 | 1.129 | 1.646 | yes | yes |
| CIN70 | 1.472 [0.646, 3.356] | 0.358 | 1.249 | 1.384 | yes | yes |

#### Supplementary Table S4. Classifier screening table

The screening table is given in 3A above, with the eligibility criteria it was judged against.

#### Supplementary Table S5. Sign counts of the frozen lists

| **Signature** | **List size** | **Risk (+1)** | **Protective (−1)** |
| --- | --- | --- | --- |
| SIA2013 | 543 | 359 | 184 |
| ANDERSEN2012 | 238 | 175 | 63 |

SIA2013's 184 protective genes, verbatim from the frozen list (file order; symbols exactly as frozen, including legacy identifiers). The list contains a visible lymphoid/immune contingent (CD79A, CD27, ICOS, FCRLA, IGLL1, LY86, LYN, CCR4, CXCR4, P2RY8, SASH3, PTPRCAP, HLA-DOA, IL6R, FLT3LG, RGS10, TBC1D10C, among others); no classification is asserted:

SLC4A8, ATP8B1, BRD8, PNPLA3, P2RY8, RASSF5, PIGW, FLT3LG, TTF2, DKFZP564O0, FLJ35773, BCLAF1, FCRLA, RAPGEF1, IL6R, CAB39L, MICAL1, UTP20, CD24, MLLT6, GUCY2C, CD79A, SHROOM2, C11ORF55, RPA4, CLN5, FLJ20309, FLJ41046, DIP2A, C1ORF150, ARHGEF3, DYNLT1, PDZD8, AMPD3, SIM2, RAB24, C19ORF63, MTG1, TMEM203, ELK1, ZNF223, IL1F6, OR11H6, FAM119A, RBM9, SLC35A4, ZNF43, TH, GALNT3, EDG4, PRKAB1, DERL3, TRIM14, PRODH, OR4D2, KLHL3, RGS10, LY86, RSC1A1, WNK2, C13ORF18, PARD6B, STS, BMP8B, PCCA, KCNH3, CHST14, RAB17, DMKN, DDX19A, B3GAT3, CHMP2A, PRX, ACTRT1, ARIH2, HCG9, TAS2R43, ZCCHC8, SPTBN5, C12ORF49, SCTR, THBS4, KANK1, AFMID, RAB6B, C7ORF54, LETMD1, PTPRCAP, GIPC1, SATB2, CCR4, CALML4, USP7, CEND1, HRNR, RBM5, TEX13B, MYO5C, P15RS, VISA, TBC1D10C, BMP2K, SGK3, AKT1, ANAPC4, DAZAP2, KIAA0406, CD27, ZER1, GLDC, ZNF626, RBP3, RNF44, EMILIN2, LOC643923, ICOS, ILF3, VAMP1, NPPA, MAP2, FBXL5, COL18A1, PDK3, CXCR4, C9ORF23, OAF, ZNF763, ADCY4, NDUFC2, PCYOX1, SGSH, GGA2, CCDC148, CSK, SASH3, 6-Sep, GDAP2, FRAT2, GNPDA1, C1ORF35, FAM38A, IGLL1, MTMR15, MYO6, SPSB1, RENBP, STC2, C6ORF170, DHX35, HSP90AB4P, LYN, ACSS1, NME3, ALKBH5, FOXO1, WNT10B, C21ORF49, SLC30A9, IL17B, LNPEP, FGD3, DCTD, MGA, BCS1L, KRTAP10-10, GTPBP10, FUT7, INSL6, CDKL5, ARRDC2, LRRC14, ARHGAP30, GPR135, PDSS2, ZFP161, PGP, RARS2, IHH, LOC285016, GPATCH1, MGAT1, LEPROTL1, HLA-DOA, RDH13

#### Supplementary Table S6. Published-formula and geometric-mean sensitivity fits (FU)

Pre-specified sensitivity (SAP v0.2 §2): each signature scored by its published formula (GEP18 published weights; FERRO3 published coefficients; IMM10 published coefficients) or, for CYT, by the geometric mean of its two genes, fitted through the same FU primary and secondary models, beside the common-rule z-mean fits. For FERRO3 the z-mean primary line is the demoted Cox line (its primary estimand is the RMST contrast; Table 1 of the main text). Source: supplementary_fu_fits_all.csv. The frozen SIA2013 list carries a per-gene published weight for all 543 genes; those weights are not a complete published scoring formula (the published instrument is a class predictor), and per the locked rule (SAP §2.1) no coefficient magnitudes were imported for any signature.

| **Signature** | **Scoring** | **Primary HR [95% CI]** | **Primary P** | **Secondary HR [95% CI]** | **Secondary P** |
| --- | --- | --- | --- | --- | --- |
| GEP18 | Common-rule z-mean | 0.963 [0.783, 1.184] | 0.722 | 0.828 [0.531, 1.290] | 0.404 |
| GEP18 | Published formula (GEP18 weights) | 0.946 [0.773, 1.158] | 0.592 | 0.850 [0.600, 1.204] | 0.359 |
| FERRO3 | Common-rule z-mean | 1.306 [1.050, 1.625] | 0.017 | 1.282 [1.020, 1.611] | 0.033 |
| FERRO3 | Published formula (FERRO3 coefficients) | 1.285 [1.032, 1.598] | 0.025 | 1.259 [1.001, 1.583] | 0.049 |
| CYT | Common-rule z-mean | 0.887 [0.723, 1.089] | 0.252 | 0.718 [0.502, 1.027] | 0.070 |
| CYT | Geometric mean (CYT_GEOMEAN) | 0.882 [0.719, 1.082] | 0.228 | 0.707 [0.495, 1.010] | 0.057 |
| IMM10 | Common-rule z-mean | 1.231 [0.996, 1.522] | 0.054 | 1.258 [1.017, 1.555] | 0.034 |
| IMM10 | Published formula (IMM10 coefficients) | 1.091 [0.891, 1.337] | 0.397 | 1.138 [0.925, 1.399] | 0.222 |

#### Supplementary Table S7. Optimism rerun at B = 1,000 (Harrell bootstrap, seed 20261128)

| **Model** | **Apparent C** | **Optimism (mean)** | **Corrected C** | **ΔC apparent** | **ΔC corrected [95% percentile CI]** |
| --- | --- | --- | --- | --- | --- |
| Clinical only | 0.7623 | 0.01229 | 0.7500 | — | — |
| + SIA2013 | 0.7923 | 0.01151 | 0.7808 | +0.0300 | +0.0308 [-0.0019, +0.0537] |
| + ANDERSEN2012 | 0.7832 | 0.01294 | 0.7703 | +0.0209 | +0.0203 [-0.0129, +0.0406] |
| + BUFFA | 0.7935 | 0.01223 | 0.7813 | +0.0312 | +0.0313 [-0.0020, +0.0512] |
| + CIN70 | 0.7790 | 0.01354 | 0.7655 | +0.0167 | +0.0155 [-0.0076, +0.0281] |

All four optimism-corrected ΔC confidence intervals included zero. We report the B = 1,000 estimates throughout the manuscript.

#### Supplementary Table S8. The 43 patients without a Dong S1–S4 assignment compared with the 201 assigned, on stage, CA19-9 and event rate

| **Characteristic** | **Assigned to S1–S4 (n = 201)** | **Unassigned (n = 43)** |
| --- | --- | --- |
| TNM stage (ordinal), level 1 | 65 (32.3%) | 13 (30.2%) |
| TNM stage (ordinal), level 2 | 66 (32.8%) | 10 (23.3%) |
| TNM stage (ordinal), level 3 | 60 (29.9%) | 17 (39.5%) |
| TNM stage (ordinal), level 4 | 10 (5.0%) | 3 (7.0%) |
| log CA19-9, median [IQR] | 3.83 [2.83, 5.47] | 3.89 [2.88, 5.13] |
| Event rate (deaths / n) | 80/201 (39.8%) | 19/43 (44.2%) |

#### Supplementary Table S9. Tier-1 scores by Dong S1–S4 subgroup (descriptive)

Descriptive only; no multiplicity adjustment; no prognostic claim.

| **Signature** | **Subgroup** | **n** | **Median** | **Q1** | **Q3** | **Minimum** | **Maximum** | **Kruskal–Wallis H** | **Descriptive P** |
| --- | --- | --- | --- | --- | --- | --- | --- | --- | --- |
| SIA2013 | S1 | 39 | 0.138 | 0.060 | 0.249 | -0.215 | 0.376 | 66.8 | 2.1×10⁻¹⁴ |
| SIA2013 | S2 | 56 | 0.026 | -0.058 | 0.126 | -0.314 | 0.278 | 66.8 | 2.1×10⁻¹⁴ |
| SIA2013 | S3 | 41 | -0.003 | -0.129 | 0.097 | -0.282 | 0.223 | 66.8 | 2.1×10⁻¹⁴ |
| SIA2013 | S4 | 65 | -0.113 | -0.179 | -0.028 | -0.319 | 0.092 | 66.8 | 2.1×10⁻¹⁴ |
| ANDERSEN2012 | S1 | 39 | 0.607 | 0.002 | 0.852 | -0.223 | 1.154 | 96.3 | 9.6×10⁻²¹ |
| ANDERSEN2012 | S2 | 56 | -0.087 | -0.206 | 0.537 | -0.596 | 1.191 | 96.3 | 9.6×10⁻²¹ |
| ANDERSEN2012 | S3 | 41 | -0.249 | -0.460 | -0.038 | -0.959 | 0.852 | 96.3 | 9.6×10⁻²¹ |
| ANDERSEN2012 | S4 | 65 | -0.447 | -0.544 | -0.331 | -0.820 | 0.051 | 96.3 | 9.6×10⁻²¹ |
| BUFFA | S1 | 39 | 0.309 | 0.071 | 0.659 | -0.696 | 1.290 | 42.5 | 3.1×10⁻⁹ |
| BUFFA | S2 | 56 | 0.028 | -0.220 | 0.285 | -0.689 | 0.870 | 42.5 | 3.1×10⁻⁹ |
| BUFFA | S3 | 41 | -0.233 | -0.573 | 0.035 | -1.359 | 0.615 | 42.5 | 3.1×10⁻⁹ |
| BUFFA | S4 | 65 | -0.169 | -0.442 | 0.078 | -0.998 | 0.583 | 42.5 | 3.1×10⁻⁹ |
| CIN70 | S1 | 39 | 0.563 | -0.062 | 0.879 | -0.567 | 1.598 | 23.4 | 3.3×10⁻⁵ |
| CIN70 | S2 | 56 | -0.207 | -0.583 | 0.105 | -1.318 | 1.257 | 23.4 | 3.3×10⁻⁵ |
| CIN70 | S3 | 41 | -0.056 | -0.567 | 0.652 | -2.056 | 1.459 | 23.4 | 3.3×10⁻⁵ |
| CIN70 | S4 | 65 | -0.183 | -0.500 | 0.252 | -1.134 | 0.946 | 23.4 | 3.3×10⁻⁵ |

#### Supplementary Table S10. Dong S1–S4 membership by TNM stage and log CA19-9 (n = 201)

Descriptive only; registered before computation; no outcome data.

| **Subgroup** | **Stage I** | **Stage II** | **Stage III** | **Stage IV** | **n** | **Log CA19-9 median [Q1, Q3]** |
| --- | --- | --- | --- | --- | --- | --- |
| S1 | 6 | 17 | 11 | 5 | 39 | 6.00 [3.86, 7.31] |
| S2 | 14 | 12 | 26 | 4 | 56 | 4.69 [2.90, 5.87] |
| S3 | 13 | 17 | 11 | 0 | 41 | 3.40 [2.79, 4.18] |
| S4 | 32 | 20 | 12 | 1 | 65 | 3.27 [2.50, 4.29] |

Chi-square (stage × subgroup): statistic 31.8, descriptive P = 2.1×10⁻⁴.

Kruskal-Wallis (log CA19-9 across subgroups): statistic 27.6, descriptive P = 4.4×10⁻⁶.

We found that stage and CA19-9 differed across subgroups: the proportion with stage I increased from S1 to S4, and median log CA19-9 declined in the same order. The association of subgroup membership with these clinical variables may partly explain the attenuation of subgroup separation after clinical adjustment.

#### Supplementary Table S11. P′ sensitivity and extended clinical model (FU; n = 244, 99 deaths)

P′ = primary model without adjuvant therapy. Extended = primary + intrahepatic metastasis + regional lymph-node metastasis + HBsAg + liver cirrhosis (zero missingness in the 244; resection margin and tumour number are not in the deposited data).

| **Signature** | **Primary HR** | **P′ HR [95% CI]** | **P′ P** | **Extended HR [95% CI]** | **Extended P** |
| --- | --- | --- | --- | --- | --- |
| LING249 | 1.022 | 1.012 [0.816, 1.255] | 0.912 | — | — |
| SIA2013 | 1.910 | 1.886 [1.478, 2.408] | 3.5×10⁻⁷ | 1.962 [1.523, 2.528] | 1.8×10⁻⁷ |
| ANDERSEN2012 | 1.698 | 1.713 [1.337, 2.193] | 2.0×10⁻⁵ | 1.703 [1.314, 2.206] | 5.6×10⁻⁵ |
| GEP18 | 0.963 | 0.957 [0.780, 1.175] | 0.676 | — | — |
| IFNG6 | 0.983 | 0.979 [0.809, 1.184] | 0.824 | — | — |
| CYT | 0.887 | 0.883 [0.720, 1.083] | 0.232 | — | — |
| CK12 | 1.008 | 1.003 [0.820, 1.226] | 0.979 | — | — |
| BUFFA | 1.646 | 1.645 [1.329, 2.037] | 4.8×10⁻⁶ | 1.711 [1.372, 2.133] | 1.8×10⁻⁶ |
| CIN70 | 1.384 | 1.391 [1.125, 1.719] | 0.002 | 1.484 [1.183, 1.860] | 6.3×10⁻⁴ |
| ESTIMATE_IMMUNE | 0.992 | 0.977 [0.793, 1.204] | 0.829 | — | — |
| ESTIMATE_STROMAL | 1.021 | 0.999 [0.820, 1.218] | 0.993 | — | — |
| IMM10 | 1.231 | 1.223 [0.990, 1.511] | 0.062 | — | — |
| FERRO3 | 1.306 | 1.299 [1.042, 1.620] | 0.020 | — | — |

#### Supplementary Table S12. GSE244807 fits for all 13 signatures

Model: signature z-score + PANMAC + ESTIMATE stromal + ESTIMATE immune (n = 246, 181 deaths). Holm adjustment across the four Tier-1 signatures.

| **Signature** | **Genes present / total** | **HR [95% CI]** | **Nominal P** | **Holm P (Tier-1 rows)** |
| --- | --- | --- | --- | --- |
| LING249 | 221/249 | 1.002 [0.774, 1.298] | 0.985 |  |
| SIA2013 | 491/543 | 1.746 [1.304, 2.337] | 1.8×10⁻⁴ | 5.4×10⁻⁴ |
| ANDERSEN2012 | 229/238 | 1.460 [1.219, 1.749] | 4.0×10⁻⁵ | 1.6×10⁻⁴ |
| GEP18 | 18/18 | 0.932 [0.737, 1.177] | 0.553 |  |
| IFNG6 | 6/6 | 0.858 [0.661, 1.114] | 0.250 |  |
| CYT | 2/2 | 0.960 [0.787, 1.172] | 0.691 |  |
| CK12 | 12/12 | 0.913 [0.707, 1.178] | 0.483 |  |
| BUFFA | 50/50 | 1.402 [1.040, 1.891] | 0.027 | 0.054 |
| CIN70 | 65/70 | 1.365 [1.006, 1.852] | 0.046 | 0.054 |
| ESTIMATE_IMMUNE | 140/141 | 0.827 [0.706, 0.970] | 0.019 |  |
| ESTIMATE_STROMAL | 136/141 | 0.842 [0.719, 0.985] | 0.032 |  |
| IMM10 | 10/10 | 1.357 [1.116, 1.650] | 0.002 |  |
| FERRO3 | 3/3 | 0.917 [0.731, 1.150] | 0.454 |  |

#### Supplementary Table S13. GSE244807 surgical-specimens-only sensitivity

We refitted the consistency-analysis model in surgical specimens only (n = 109, 70 deaths), recalculating scores within the subset. The full cohort comprised 246 patients (181 deaths; 109 surgical specimens and 137 biopsies as deposited). We report this comparison descriptively.

| **Signature** | **Surgical-only HR [95% CI]** | **P** | **Full-cohort HR [95% CI]** |
| --- | --- | --- | --- |
| LING249 | 1.144 [0.766, 1.708] | 0.512 | 1.002 [0.774, 1.298] |
| SIA2013 | 2.101 [1.343, 3.289] | 0.001 | 1.746 [1.304, 2.337] |
| ANDERSEN2012 | 1.495 [1.180, 1.895] | 8.7×10⁻⁴ | 1.460 [1.219, 1.749] |
| GEP18 | 0.738 [0.431, 1.264] | 0.269 | 0.932 [0.737, 1.177] |
| IFNG6 | 0.941 [0.623, 1.420] | 0.772 | 0.858 [0.661, 1.114] |
| CYT | 0.722 [0.472, 1.103] | 0.132 | 0.960 [0.787, 1.172] |
| CK12 | 0.678 [0.399, 1.152] | 0.150 | 0.913 [0.707, 1.178] |
| BUFFA | 1.651 [1.105, 2.469] | 0.014 | 1.402 [1.040, 1.891] |
| CIN70 | 1.567 [1.074, 2.285] | 0.020 | 1.365 [1.006, 1.852] |
| ESTIMATE_IMMUNE | 0.989 [0.760, 1.288] | 0.934 | 0.827 [0.706, 0.970] |
| ESTIMATE_STROMAL | 0.998 [0.763, 1.306] | 0.988 | 0.842 [0.719, 0.985] |
| IMM10 | 1.286 [1.046, 1.581] | 0.017 | 1.357 [1.116, 1.650] |
| FERRO3 | 1.061 [0.739, 1.522] | 0.749 | 0.917 [0.731, 1.150] |

When we restricted the analysis to surgical specimens, the two ESTIMATE scores no longer showed the protective associations observed in the full cohort (HRs 0.989 and 0.998), consistent with a specimen-type composition effect.

#### Supplementary Table S14. Full benchmark tables: (a) complete FU results, (b) external-cohort fits with derivation annotations and (c) matched-null percentiles and proliferation annotations

(a) Complete FU results. One line per signature. FU primary model: signature + TNM stage (ordinal) + log CA19-9 + vascular invasion + adjuvant therapy + tumour diameter. FU secondary model: primary + PANMAC + ESTIMATE stromal + ESTIMATE immune (S−E variant for the two ESTIMATE signatures).

| **Signature (coverage)** | **Primary estimand** | **FU primary effect [95% CI]** | **Primary P; BH P** | **LRT P; ΔC (apparent; optimism-corrected)** | **FU secondary effect [95% CI]; P** | **Tier** |
| --- | --- | --- | --- | --- | --- | --- |
| SIA2013 (507/543) | Cox HR | 1.910 [1.498, 2.435] | P=1.8×10⁻⁷; BH=2.3×10⁻⁶ | LRT=1.9×10⁻⁷; ΔC=+0.0300 (corr. +0.0308) | 1.927 [1.492, 2.488]; P=4.9×10⁻⁷ | 1 |
| ANDERSEN2012 (233/238) | Cox HR | 1.698 [1.322, 2.180] | P=3.3×10⁻⁵; BH=1.4×10⁻⁴ | LRT=3.7×10⁻⁵; ΔC=+0.0209 (corr. +0.0203) | 1.690 [1.311, 2.178]; P=5.1×10⁻⁵ | 1 |
| BUFFA (49/50) | Cox HR | 1.646 [1.331, 2.034] | P=4.1×10⁻⁶; BH=2.7×10⁻⁵ | LRT=7.7×10⁻⁶; ΔC=+0.0312 (corr. +0.0313) | 1.723 [1.372, 2.164]; P=2.9×10⁻⁶ | 1 |
| CIN70 (68/70) | Cox HR | 1.384 [1.118, 1.712] | P=0.0028; BH=0.0091 | LRT=0.0027; ΔC=+0.0167 (corr. +0.0155) | 1.576 [1.206, 2.059]; P=8.5×10⁻⁴ | 1 |
| LING249 (214/249) | Cox HR | 1.022 [0.823, 1.268] | P=0.847; BH=0.940 | LRT=0.847; ΔC=+0.0003 | 1.084 [0.834, 1.409]; P=0.547 | 4 |
| GEP18 (18/18) | Cox HR | 0.963 [0.783, 1.184] | P=0.722; BH=0.940 | LRT=0.720; ΔC=+0.0009 | 0.828 [0.531, 1.290]; P=0.404 | 4 |
| IFNG6 (6/6) | Cox HR | 0.983 [0.812, 1.190] | P=0.861; BH=0.940 | LRT=0.861; ΔC=+0.0005 | 0.940 [0.702, 1.257]; P=0.674 | 4 |
| CYT (2/2) | Cox HR | 0.887 [0.723, 1.089] | P=0.252; BH=0.546 | LRT=0.249; ΔC=+0.0019 | 0.718 [0.502, 1.027]; P=0.070 | 4 |
| CK12 (12/12) | Cox HR | 1.008 [0.824, 1.234] | P=0.935; BH=0.940 | LRT=0.935; ΔC=-0.0006 | 1.019 [0.676, 1.538]; P=0.927 | 4 |
| ESTIMATE_IMMUNE (141/141) | Cox HR | 0.992 [0.803, 1.225] | P=0.940; BH=0.940 | LRT=0.940; ΔC=-0.0006 | 0.815 [0.573, 1.157]; P=0.253 | 4 |
| ESTIMATE_STROMAL (140/141) | Cox HR | 1.021 [0.834, 1.251] | P=0.838; BH=0.940 | LRT=0.838; ΔC=-0.0011 | 0.960 [0.749, 1.231]; P=0.749 | 4 |
| IMM10 (10/10) | Cox HR | 1.231 [0.996, 1.522] | P=0.054; BH=0.141 | LRT=0.060; ΔC=+0.0093 | 1.258 [1.017, 1.555]; P=0.034 | 4 |
| FERRO3 (3/3) | RMST (PH failure) | −46.5 days [−133, +43] | P=0.321; BH=0.596 | — | 1.282 [1.020, 1.611]; P=0.033 | 4 |

Notes. For FERRO3, the primary effect is the RMST difference at τ = 3 years between score halves (bootstrap 95% CI), and the P entering BH is the RMST P = 0.321, an unadjusted, median-dichotomised contrast, unlike the other 12 BH inputs (adjusted continuous Cox Wald P values). Coverage in parentheses is genes present in FU / genes in the published list. Optimism-corrected ΔC values are from the B = 1,000 rerun. Corrected ΔC values exceeding the apparent values (SIA2013, BUFFA) are within Monte Carlo error (MC SE 0.00045 and 0.00041). The excess arises because the clinical model's estimated optimism (0.01229) exceeded the signature models' (0.01151 and 0.01223), so the correction to ΔC is positive. FERRO3's demoted Cox quantities (HR 1.306, 95% CI 1.050–1.625; LRT P = 0.017; ΔC +0.0020) are shown for reference only.

(b) External-cohort fits.

| **Signature** | **GSE107943 HR [95% CI]** | **TCGA-CHOL HR [95% CI]** | **E-MTAB-6389 HR [95% CI]** |
| --- | --- | --- | --- |
| SIA2013 | 2.471 [1.050, 5.815] (independent) (512/543) | 1.685 [0.767, 3.701] (independent) (493/543) | 1.565 [1.056, 2.318] (independent) (483/543) |
| ANDERSEN2012 | 2.280 [1.109, 4.686] (independent) (234/238) | 1.193 [0.693, 2.053] (independent) (229/238) | 1.766 [1.244, 2.508] (independent) (226/238) |
| BUFFA | 2.248 [1.281, 3.944] (independent) (49/50) | 1.129 [0.585, 2.182] (independent) (50/50) | 1.569 [1.102, 2.233] (independent) (44/50) |
| CIN70 | 1.825 [0.989, 3.369] (independent) (68/70) | 1.249 [0.618, 2.525] (independent) (65/70) | 1.384 [0.937, 2.044] (independent) (64/70) |
| LING249 | 0.392 [0.162, 0.951] (independent) (224/249) | 0.820 [0.436, 1.543] (independent) (245/249) | 2.161 [1.217, 3.835] (independent) (202/249) |
| GEP18 | 0.784 [0.314, 1.958] (independent) (18/18) | 1.462 [0.435, 4.914] (independent) (18/18) | 0.677 [0.363, 1.263] (independent) (16/18) |
| IFNG6 | 1.189 [0.608, 2.325] (independent) (6/6) | 1.148 [0.443, 2.978] (independent) (6/6) | 0.755 [0.432, 1.318] (independent) (6/6) |
| CYT | 0.535 [0.231, 1.238] (independent) (2/2) | 0.912 [0.424, 1.961] (independent) (2/2) | 0.671 [0.376, 1.198] (independent) (2/2) |
| CK12 | 1.619 [0.732, 3.583] (independent) (12/12) | 1.835 [0.537, 6.267] (independent) (12/12) | 0.460 [0.188, 1.128] (independent) (12/12) |
| ESTIMATE_IMMUNE | 1.708 [0.652, 4.470] (independent) (141/141) | 0.681 [0.269, 1.720] (independent) (140/141) | 1.027 [0.574, 1.837] (independent) (138/141) |
| ESTIMATE_STROMAL | 1.500 [0.827, 2.719] (independent) (139/141) | 0.716 [0.352, 1.459] (independent) (136/141) | 1.331 [0.863, 2.055] (independent) (136/141) |
| IMM10 | 3.891 [1.655, 9.152] (derivation — not validation) (10/10) | 2.268 [1.245, 4.132] (derivation — not validation) (10/10) | 2.916 [2.013, 4.224] (derivation — not validation) (10/10) |
| FERRO3 | 1.578 [0.831, 2.997] (derivation — not validation) (3/3) | 2.931 [1.468, 5.850] (derivation — not validation) (3/3) | 1.098 [0.817, 1.476] (independent) (2/3) |

Notes. IMM10 is derivation in all three external cohorts; FERRO3 is derivation in GSE107943 and TCGA-CHOL and independent only in E-MTAB-6389. ESTIMATE and CYT were developed on pan-cancer compendia including TCGA expression data, not fitted to cholangiocarcinoma outcome; their TCGA-CHOL fits are labelled (independent) on that basis.

(c) Matched-null percentiles and proliferation annotations.

| **Signature (coverage)** | **Null percentile (empirical P)** | **Spearman ρ with CIN70** | **+CIN70 sensitivity** |
| --- | --- | --- | --- |
| SIA2013 (507/543) | 100th (p ≤ 0.001) | 0.488 | 1.848 [1.391, 2.456] |
| ANDERSEN2012 (233/238) | 100th (p ≤ 0.001) | 0.307 | 1.607 [1.238, 2.085] |
| BUFFA (49/50) | 100th (p ≤ 0.001) | 0.592 | 1.603 [1.223, 2.102] |
| CIN70 (68/70) | 100th (p ≤ 0.001) | Reference | n/a (adjustment covariate) |
| LING249 (214/249) | 13th (p=0.870) | -0.095 | 1.037 [0.832, 1.292] |
| GEP18 (18/18) | 19.5 (p=0.805) | 0.001 | 0.928 [0.757, 1.137] |
| IFNG6 (6/6) | 9.8 (p=0.902) | 0.132 | 0.908 [0.747, 1.104] |
| CYT (2/2) | 51.5 (p=0.486) | -0.073 | 0.858 [0.700, 1.052] |
| CK12 (12/12) | 4.3 (p=0.957) | 0.046 | 0.966 [0.790, 1.181] |
| ESTIMATE_IMMUNE (141/141) | ≈5th (p=0.950) | -0.091 | 0.996 [0.806, 1.232] |
| ESTIMATE_STROMAL (140/141) | ≈4.4 (p=0.956) | -0.383 | 1.171 [0.937, 1.462] |
| IMM10 (10/10) | 85.7 (p=0.144) | 0.121 | 1.178 [0.956, 1.453] |
| FERRO3 (3/3) | 91st (p=0.091) | 0.312 | 1.176 [0.929, 1.489] |

Notes. Null percentile is the percentile of the observed |z| among 1,000 matched random signatures carried through the primary model; empirical P = (r + 1)/(n + 1). For CIN70, the +CIN70 sensitivity cell reads “n/a (adjustment covariate)” because CIN70 is itself the adjustment covariate. ESTIMATE percentiles (≈) compare algorithm scores with z-mean null sets and are approximate.

#### Supplementary Table S15. Pairwise Spearman correlation matrix among the four Tier-1 primary scores in FU (n = 244)

The six pairwise values, as plotted in Figure 3A of the main text.

| **Pair** | **Spearman ρ** |
| --- | --- |
| SIA2013 – ANDERSEN2012 | 0.765 |
| SIA2013 – BUFFA | 0.674 |
| SIA2013 – CIN70 | 0.488 |
| ANDERSEN2012 – BUFFA | 0.459 |
| ANDERSEN2012 – CIN70 | 0.307 |
| BUFFA – CIN70 | 0.592 |

#### Supplementary Table S16. Random-set correlation null and external correlation matrices

**(a) Percentiles of the observed Tier-1 correlations in each pair's own SIGN-MATCHED random-set null (250 families × 4 mutually disjoint random sets matched on size, expression profile and sign composition; 250 values per pair; pair-specific null medians and 95th percentiles tabulated below; the pooled distribution (1,500 values; median ρ = 0.662, 95th percentile 0.784) is retained only in the family-maximum and family-mean rows).** Sign designations matched to each mimicked signature's FU-measurable sign counts: SIA2013 340 positive / 167 negative of 507; ANDERSEN2012 173/60 of 233; BUFFA 49/0 of 49; CIN70 68/0 of 68.

| **Pair** | **Observed ρ** | **Null median (pair-specific)** | **Null 95th pct (pair-specific)** | **Pair-specific percentile of observed** |
| --- | --- | --- | --- | --- |
| SIA2013 – ANDERSEN2012 | 0.765 | 0.673 | 0.785 | 90.0 |
| SIA2013 – BUFFA | 0.674 | 0.609 | 0.745 | 76.8 |
| SIA2013 – CIN70 | 0.488 | 0.719 | 0.808 | 1.6 |
| ANDERSEN2012 – BUFFA | 0.459 | 0.586 | 0.705 | 16.0 |
| ANDERSEN2012 – CIN70 | 0.307 | 0.721 | 0.805 | 0.0 |
| BUFFA – CIN70 | 0.592 | 0.637 | 0.767 | 27.2 |
| Family maximum | 0.765 | 0.758 | 0.825 | 55.6 |
| Family mean | 0.548 | 0.649 | 0.732 | 3.6 |

**(b) Incidentally significant null sets** (936 saved null sets with nominal primary-model P < 0.05), split by the direction of each set's own primary-model association (risk-direction, z > 0: 181 sets; protective-direction, z < 0: 755 sets). Correlations are Spearman ρ between the set's score and the Tier-1 score, with no direction alignment applied; we calculated medians from the saved per-set correlations without refitting. A pooled signed median would mix the two directions and is not interpretable, so medians are reported by direction. The 936 sets are those with nominal primary-model P < 0.05 among the 13,000 saved null sets (13 signatures × 1,000 sets). We observed approximately symmetric medians for SIA2013 (+0.285 / −0.280) and BUFFA (+0.254 / −0.248) but not for ANDERSEN2012 (+0.370 / −0.165) or CIN70 (+0.223 / −0.139), where risk-direction sets align roughly twice as strongly; overall, incidentally significant sets showed no consistent positive alignment with the Tier-1 scores, and median |ρ| ranged from 0.16 to 0.28.

| **Tier-1 score** | **Median ρ, risk-direction sets (n = 181)** | **Median ρ, protective-direction sets (n = 755)** | **Median \|ρ\|** | **95th pct \|ρ\|** | **Max \|ρ\|** |
| --- | --- | --- | --- | --- | --- |
| SIA2013 | +0.285 | −0.280 | 0.281 | 0.479 | 0.647 |
| ANDERSEN2012 | +0.370 | −0.165 | 0.197 | 0.530 | 0.770 |
| BUFFA | +0.254 | −0.248 | 0.249 | 0.454 | 0.656 |
| CIN70 | +0.223 | −0.139 | 0.155 | 0.380 | 0.834 |

**(c) Tier-1 pairwise Spearman correlations by cohort** (expression only; n in parentheses):

| **Pair** | **FU (244)** | **GSE107943 (30)** | **TCGA-CHOL (35)** | **E-MTAB-6389 (76)** | **GSE244807 (246)** |
| --- | --- | --- | --- | --- | --- |
| ANDERSEN2012 – BUFFA | 0.459 | 0.649 | 0.498 | 0.689 | 0.681 |
| ANDERSEN2012 – CIN70 | 0.307 | 0.563 | 0.473 | 0.497 | 0.668 |
| BUFFA – CIN70 | 0.592 | 0.677 | 0.667 | 0.730 | 0.932 |
| SIA2013 – ANDERSEN2012 | 0.765 | 0.715 | 0.676 | 0.766 | 0.744 |
| SIA2013 – BUFFA | 0.674 | 0.611 | 0.775 | 0.727 | 0.947 |
| SIA2013 – CIN70 | 0.488 | 0.620 | 0.497 | 0.496 | 0.893 |

#### Supplementary Table S17. Dimensionality, hypoxia and content adjustments (FU)

**(a) PCA of the four Tier-1 scores.** We found that PC1 explained 66.2% of the variance (PC2 20.1%, PC3 9.2%, PC4 4.5%). PC1 loadings were 0.562 for SIA2013, 0.461 for ANDERSEN2012, 0.526 for BUFFA and 0.441 for CIN70 (all positive). In the primary model, PC1 had HR 1.881 [1.496, 2.366], P = 6.7×10⁻⁸. We use PC1 to summarise the four scores rather than propose a new prognostic instrument; its HR is estimated in-sample.

**(b) Joint model** (clinical covariates + all four scores):

| **Signature** | **Joint HR [95% CI]** | **Wald P** | **LRT P beyond the other three + clinical** |
| --- | --- | --- | --- |
| SIA2013 | 1.449 [0.983, 2.137] | 0.061 | 0.059 |
| ANDERSEN2012 | 1.224 [0.879, 1.705] | 0.232 | 0.236 |
| BUFFA | 1.242 [0.904, 1.706] | 0.181 | 0.185 |
| CIN70 | 0.984 [0.747, 1.297] | 0.911 | 0.911 |

**(c) Winter hypoxia adjustment.** The Winter index (WINTER_HYPOXIA_UP, 95 genes; 89 present in FU; missing: CDC50B, CLMB, COXFA4L2, CXCL8, EEF1AKMT4, PEDS1) had primary-model HR 1.553 [1.280, 1.883], P = 8.0×10⁻⁶.

| **Signature** | **ρ with Winter** | **Primary HR** | **+ Winter HR [95% CI]** | **Adjusted P** |
| --- | --- | --- | --- | --- |
| SIA2013 | 0.658 | 1.910 | 1.712 [1.241, 2.363] | 0.0011 |
| ANDERSEN2012 | 0.514 | 1.698 | 1.446 [1.092, 1.914] | 0.010 |
| BUFFA | 0.882 | 1.646 | 1.573 [0.923, 2.681] | 0.096 |
| CIN70 | 0.444 | 1.384 | 1.137 [0.883, 1.464] | 0.318 |

**(d) Purity / hepatocyte adjustment.** ESTIMATE purity (Yoshihara formula applied to the saved ESTIMATE outputs) is used as a monotone content covariate; because the saved scores are on a large ssGSEA scale, the values are not calibrated purity fractions (median 0.080, IQR -0.140 to 0.263, range -0.679 to 0.778) and must not be quoted as purity fractions.

| **Signature** | **Primary HR** | **+ purity HR [95% CI]** | **+ purity + hepatocyte HR [95% CI]** |
| --- | --- | --- | --- |
| SIA2013 | 1.910 | 1.911 [1.499, 2.437] | 1.903 [1.479, 2.448] |
| ANDERSEN2012 | 1.698 | 1.698 [1.323, 2.180] | 1.689 [1.305, 2.186] |
| BUFFA | 1.646 | 1.686 [1.354, 2.099] | 1.837 [1.406, 2.399] |
| CIN70 | 1.384 | 1.402 [1.130, 1.739] | 1.381 [1.110, 1.719] |

Partial correlations with purity and hepatocyte score partialled out: SIA2013 – ANDERSEN2012 0.776 (raw 0.765); SIA2013 – BUFFA 0.685 (raw 0.674); SIA2013 – CIN70 0.484 (raw 0.488); ANDERSEN2012 – BUFFA 0.438 (raw 0.459); ANDERSEN2012 – CIN70 0.347 (raw 0.307); BUFFA – CIN70 0.589 (raw 0.592).

**(e) Per-cohort PC1 shares against the sign-matched random-family null.**

| **Cohort** | **n** | **Observed PC1 share** | **Null median** | **Null 95th pct** | **Percentile of observed** |
| --- | --- | --- | --- | --- | --- |
| FU | 244 | 66.2% | 79.1% | 83.7% | 0.0 |
| GSE107943 | 30 | 74.7% | 84.9% | 89.5% | 0.8 |
| TCGA-CHOL | 35 | 68.2% | 91.7% | 94.0% | 0.0 |
| E-MTAB-6389 | 76 | 72.4% | 55.9% | 65.6% | 100.0 |
| GSE244807 | 246 | 84.8% | 98.1% | 98.6% | 0.0 |

In four of five cohorts, we found that PC1 explained a smaller proportion of variance in the Tier-1 scores than in sign-matched random families. E-MTAB-6389 was the exception; in this microarray cohort the random families were less correlated (null median PC1 share 55.9%).

#### Supplementary Table S18. Joint models of the four Tier-1 signatures and block likelihood-ratio tests in FU and GSE244807 (post hoc)

In each cohort we fitted a Cox proportional-hazards model containing the cohort covariates and the four Tier-1 signature z-scores (HR per SD). We report nominal block-test P values here; Holm adjustment across four block tests is reported in the main text. All other P values are nominal, and the analysis is exploratory.

**FU** (n = 244, 99 deaths). Covariates: TNM stage (ordinal), log CA19-9, vascular invasion, adjuvant therapy, tumour diameter (the primary clinical model).

| **Signature** | **Joint HR** | **95% CI** | **Nominal P** | **VIF** |
| --- | --- | --- | --- | --- |
| SIA2013 | 1.449 | 0.983–2.137 | 0.061 | 3.77 |
| ANDERSEN2012 | 1.224 | 0.879–1.705 | 0.232 | 2.78 |
| BUFFA | 1.242 | 0.904–1.706 | 0.181 | 2.56 |
| CIN70 | 0.984 | 0.747–1.297 | 0.911 | 1.67 |

Block likelihood-ratio tests (full joint model vs the model without the block):

| **Block tested** | **χ²** | **df** | **Nominal P** |
| --- | --- | --- | --- |
| {SIA2013, ANDERSEN2012} beyond covariates + {BUFFA, CIN70} | 10.46 | 2 | 0.005 |
| {BUFFA, CIN70} beyond covariates + {SIA2013, ANDERSEN2012} | 2.07 | 2 | 0.356 |

**GSE244807** (n = 246, 181 deaths). Covariates: PANMAC score and ESTIMATE stromal and immune scores; no clinical covariates are deposited for this cohort.

| **Signature** | **Joint HR** | **95% CI** | **Nominal P** | **VIF** |
| --- | --- | --- | --- | --- |
| SIA2013 | 1.841 | 1.057–3.208 | 0.031 | 14.97 |
| ANDERSEN2012 | 1.361 | 1.103–1.680 | 0.004 | 2.08 |
| BUFFA | 0.890 | 0.500–1.585 | 0.692 | 15.43 |
| CIN70 | 0.798 | 0.509–1.249 | 0.323 | 8.34 |

Block likelihood-ratio tests (full joint model vs the model without the block):

| **Block tested** | **χ²** | **df** | **Nominal P** |
| --- | --- | --- | --- |
| {SIA2013, ANDERSEN2012} beyond covariates + {BUFFA, CIN70} | 17.89 | 2 | 1.31×10⁻⁴ |
| {BUFFA, CIN70} beyond covariates + {SIA2013, ANDERSEN2012} | 1.71 | 2 | 0.426 |

Supplementary Table S18 (continued). One-degree-of-freedom likelihood-ratio tests: each classical signature beyond the cohort covariates plus the {BUFFA, CIN70} pair, and the symmetric tests for BUFFA and CIN70 (post hoc). HR is the added signature's per-1-SD hazard ratio in the larger model. FU covariates: the primary clinical model. GSE244807 covariates: PANMAC and ESTIMATE stromal/immune scores.

| **Cohort** | **Test** | **HR in larger model [95% CI]** | **χ² (df = 1)** | **LRT P** |
| --- | --- | --- | --- | --- |
| FU | SIA2013 beyond covariates + {BUFFA, CIN70} | 1.646 [1.186, 2.284] | 9.06 | 0.003 |
| FU | ANDERSEN2012 beyond covariates + {BUFFA, CIN70} | 1.446 [1.100, 1.902] | 6.91 | 0.009 |
| FU | BUFFA beyond covariates + {SIA2013, ANDERSEN2012} | 1.232 [0.928, 1.635] | 2.06 | 0.152 |
| FU | CIN70 beyond covariates + {SIA2013, ANDERSEN2012} | 1.071 [0.840, 1.367] | 0.31 | 0.579 |
| GSE244807 | SIA2013 beyond covariates + {BUFFA, CIN70} | 2.328 [1.387, 3.907] | 9.86 | 0.002 |
| GSE244807 | ANDERSEN2012 beyond covariates + {BUFFA, CIN70} | 1.458 [1.195, 1.779] | 13.38 | 2.54×10⁻⁴ |
| GSE244807 | BUFFA beyond covariates + {SIA2013, ANDERSEN2012} | 0.794 [0.465, 1.356] | 0.72 | 0.395 |
| GSE244807 | CIN70 beyond covariates + {SIA2013, ANDERSEN2012} | 0.771 [0.509, 1.166] | 1.55 | 0.213 |

Supplementary Table S18 (continued). GSE244807 joint model with a specimen-type term added (full cohort, n = 246, 181 deaths; post hoc).

| Signature | Joint HR | | 95% CI | | Nominal P | | VIF |
| --- | --- | --- | --- | --- | --- | --- | --- |
| SIA2013 | 1.429 | | 0.782–2.612 | | 0.246 | | 15.83 |
| ANDERSEN2012 | 1.381 | | 1.118–1.706 | | 0.003 | | 2.12 |
| BUFFA | 0.989 | | 0.550–1.778 | | 0.970 | | 15.79 |
| CIN70 | 0.718 | | 0.455–1.134 | | 0.155 | | 8.67 |
| Block tested | | χ² | | df | | Nominal P | |
| {SIA2013, ANDERSEN2012} beyond covariates + {BUFFA, CIN70} | | 13.30 | | 2 | | 0.001 | |
| {BUFFA, CIN70} beyond covariates + {SIA2013, ANDERSEN2012} | | 2.53 | | 2 | | 0.282 | |

Supplementary Table S18 (continued). GSE244807 joint model in surgical specimens only (n = 109, 70 deaths; post hoc). Source: posthoc_block_specimen_2026-11-29.csv (analysis B).

| Signature | Joint HR | | 95% CI | | Nominal P | | VIF |
| --- | --- | --- | --- | --- | --- | --- | --- |
| SIA2013 | 2.104 | | 0.722–6.127 | | 0.173 | | 12.56 |
| ANDERSEN2012 | 1.535 | | 1.063–2.218 | | 0.022 | | 1.34 |
| BUFFA | 0.951 | | 0.350–2.579 | | 0.921 | | 14.81 |
| CIN70 | 0.981 | | 0.433–2.220 | | 0.962 | | 5.97 |
| Block tested | | χ² | | df | | Nominal P | |
| {SIA2013, ANDERSEN2012} beyond covariates + {BUFFA, CIN70} | | 9.04 | | 2 | | 0.011 | |
| {BUFFA, CIN70} beyond covariates + {SIA2013, ANDERSEN2012} | | 0.02 | | 2 | | 0.989 | |

Supplementary Table S18 (continued). Mutual adjustment of SIA2013 and ANDERSEN2012 in FU (joint Cox model with both scores and the primary clinical covariates; n = 244, 99 deaths; post hoc).

| **Signature** | **Joint HR [95% CI]** | **Wald P** | **LRT P for adding this signature to the other's model** |
| --- | --- | --- | --- |
| SIA2013 | 1.697 [1.244, 2.314] | 8.4×10⁻⁴ | 7.1×10⁻⁴ |
| ANDERSEN2012 | 1.220 [0.878, 1.694] | 0.235 | 0.240 |

VIF = variance inflation factor, computed on the standardised predictor matrix of the fitted joint model: each term regressed (OLS, with intercept) on all remaining terms over the cohort analysis rows; VIF = 1 / (1 − R²).

#### Supplementary Table S19. Genotype stratification of RC1 and the four Tier-1 signature scores (FU, n = 238 with whole-exome sequencing)

(a) RC1_z

| **Alteration** | **n altered / tested** | **Median altered** | **Median unaltered** | **Difference** | **Nominal P** | **Cohen's d** |
| --- | --- | --- | --- | --- | --- | --- |
| KRAS altered | 41/238 | 0.974 | −0.229 | 1.203 | 2.9×10⁻¹⁰ | +1.21 |
| IDH1/2 altered | 41/238 | −0.357 | 0.051 | −0.408 | 0.0043 | −0.56 |
| IDH1 altered | 30/238 | −0.315 | 0.038 | −0.353 | 0.023 | −0.50 |
| IDH2 altered | 11/238 | −0.479 | 0.019 | −0.498 | 0.124 | −0.57 |
| FGFR2 fusion | 28/238 | −0.641 | 0.079 | −0.719 | 4.4×10⁻⁵ | −0.93 |

(b) Tier-1 signature scores

| **Signature** | **Alteration** | **n altered** | **Median altered** | **Median unaltered** | **Nominal P** | **Cohen's d** |
| --- | --- | --- | --- | --- | --- | --- |
| SIA2013 | KRAS altered | 41 | 0.152 | −0.028 | 2.0×10⁻⁸ | +1.04 |
| SIA2013 | IDH1/2 altered | 41 | −0.012 | 0.006 | 0.432 | −0.19 |
| SIA2013 | FGFR2 fusion | 28 | −0.075 | 0.015 | 0.0088 | −0.60 |
| ANDERSEN2012 | KRAS altered | 41 | 0.687 | −0.223 | 3.7×10⁻¹² | +1.52 |
| ANDERSEN2012 | IDH1/2 altered | 41 | −0.223 | −0.123 | 0.0088 | −0.70 |
| ANDERSEN2012 | FGFR2 fusion | 28 | −0.344 | −0.112 | 0.0028 | −0.81 |
| BUFFA | KRAS altered | 41 | 0.094 | −0.013 | 0.026 | +0.41 |
| BUFFA | IDH1/2 altered | 41 | 0.094 | −0.016 | 0.577 | +0.04 |
| BUFFA | FGFR2 fusion | 28 | −0.036 | 0.017 | 0.796 | −0.08 |
| CIN70 | KRAS altered | 41 | −0.005 | −0.056 | 0.694 | +0.06 |
| CIN70 | IDH1/2 altered | 41 | −0.127 | −0.036 | 0.253 | −0.26 |
| CIN70 | FGFR2 fusion | 28 | −0.244 | −0.041 | 0.172 | −0.27 |

#### Supplementary Table S20. RC1 identity: construction constants and summary, de-circularised CAMERA enrichment, and Dong proteome concordance (excerpt; the full gene-level and protein-level tables are in the deposited archive)

(a) Frozen transfer constants (FU OLS residualisation on BUFFA, CIN70 and Winter; residual SDs and PC1 loadings in Supplementary Methods)

| **Signature** | **Intercept** | **BUFFA** | **CIN70** | **Winter** | **Residual mean** |
| --- | --- | --- | --- | --- | --- |
| SIA2013 | 0 | 0.0974493915 | 0.0313517377 | 0.1302774219 | 0 |
| ANDERSEN2012 | 0 | −0.2983401997 | 0.0466883706 | 0.9602661403 | 0 |

(b) RC1 construction and identity summary (FU, n = 244)

| **Quantity** | **Value** |
| --- | --- |
| Winter genes present (of 95) | 89 |
| Correlation of the two residuals | 0.645 |
| PC1 share of the residuals' variance | 0.822 |
| Correlation of RC1_z with each residual | 0.907 |
| {SIA2013, ANDERSEN2012} beyond clinical + BUFFA + CIN70, χ² (2 df) | 10.463 |
| RC1_z beyond clinical + BUFFA + CIN70, χ² (1 df) | 10.646 |
| RC1_z beyond clinical + BUFFA + CIN70, P | 0.0011 |
| RC1_z HR per SD in that model | 1.510 |
| RC1_z HR 95% CI | 1.174–1.943 |
| Pair beyond clinical + BUFFA + CIN70 + RC1_z, χ² (2 df) | 0.301 |
| Pair beyond clinical + BUFFA + CIN70 + RC1_z, P | 0.860 |
| Positive-pole genes (\|r\| ≥ 0.30, q < 0.05) | 1,159 |
| Negative-pole genes (\|r\| ≥ 0.30, q < 0.05) | 1,946 |
| Median RC1_z, Dong S1 | 0.608 |
| Median RC1_z, Dong S2 | 0.136 |
| Median RC1_z, Dong S3 | 0.332 |
| Median RC1_z, Dong S4 | −0.645 |
| Kruskal–Wallis H across S1–S4 (n = 201; descriptive) | 62.0 |
| Kruskal–Wallis P (descriptive) | 2.2×10⁻¹³ |

(c) CAMERA, MSigDB Hallmark, all 50 sets (SIA2013 and ANDERSEN2012 genes removed; FDR is Benjamini–Hochberg within the library)

| **Gene set** | **Genes** | **Direction** | **P** | **FDR** |
| --- | --- | --- | --- | --- |
| Oxidative Phosphorylation | 178 | Down | 5.4×10⁻¹⁴ | 2.7×10⁻¹² |
| Inflammatory Response | 186 | Up | 7.8×10⁻¹² | 2.0×10⁻¹⁰ |
| Interferon Alpha Response | 91 | Up | 8.6×10⁻¹⁰ | 1.1×10⁻⁸ |
| Interferon Gamma Response | 188 | Up | 8.8×10⁻¹⁰ | 1.1×10⁻⁸ |
| Coagulation | 119 | Up | 2.5×10⁻⁹ | 2.5×10⁻⁸ |
| TNF-alpha Signaling via NF-kB | 187 | Up | 1.4×10⁻⁸ | 1.2×10⁻⁷ |
| Allograft Rejection | 182 | Up | 2.7×10⁻⁸ | 1.9×10⁻⁷ |
| Complement | 180 | Up | 4.3×10⁻⁸ | 2.7×10⁻⁷ |
| Epithelial Mesenchymal Transition | 166 | Up | 8.2×10⁻⁸ | 4.6×10⁻⁷ |
| IL-6/JAK/STAT3 Signaling | 83 | Up | 1.4×10⁻⁷ | 6.8×10⁻⁷ |
| Xenobiotic Metabolism | 187 | Up | 4.9×10⁻⁶ | 2.2×10⁻⁵ |
| IL-2/STAT5 Signaling | 181 | Up | 6.0×10⁻⁶ | 2.5×10⁻⁵ |
| Apoptosis | 147 | Up | 8.4×10⁻⁶ | 3.2×10⁻⁵ |
| KRAS Signaling Up | 169 | Up | 6.3×10⁻⁵ | 2.2×10⁻⁴ |
| Myc Targets V1 | 183 | Down | 4.5×10⁻⁴ | 0.0015 |
| Androgen Response | 90 | Up | 6.9×10⁻⁴ | 0.0022 |
| Estrogen Response Late | 179 | Up | 8.2×10⁻⁴ | 0.0024 |
| Estrogen Response Early | 180 | Up | 0.002 | 0.0055 |
| Cholesterol Homeostasis | 64 | Up | 0.0021 | 0.0056 |
| Hypoxia | 176 | Up | 0.0031 | 0.0078 |
| Apical Junction | 170 | Up | 0.0033 | 0.0078 |
| p53 Pathway | 178 | Up | 0.0042 | 0.0096 |
| UV Response Dn | 130 | Up | 0.0061 | 0.013 |
| Glycolysis | 178 | Up | 0.012 | 0.026 |
| TGF-beta Signaling | 52 | Up | 0.013 | 0.026 |
| Bile Acid Metabolism | 109 | Up | 0.033 | 0.064 |
| mTORC1 Signaling | 177 | Up | 0.038 | 0.071 |
| DNA Repair | 140 | Down | 0.106 | 0.183 |
| Myc Targets V2 | 55 | Down | 0.106 | 0.183 |
| Apical Surface | 37 | Up | 0.133 | 0.222 |
| KRAS Signaling Dn | 187 | Up | 0.176 | 0.283 |
| Myogenesis | 193 | Up | 0.248 | 0.387 |
| Peroxisome | 98 | Up | 0.258 | 0.391 |
| Angiogenesis | 30 | Up | 0.284 | 0.416 |
| UV Response Up | 146 | Up | 0.291 | 0.416 |
| Mitotic Spindle | 179 | Up | 0.455 | 0.633 |
| Fatty Acid Metabolism | 147 | Up | 0.492 | 0.664 |
| Hedgehog Signaling | 34 | Up | 0.528 | 0.695 |
| E2F Targets | 183 | Down | 0.551 | 0.707 |
| Spermatogenesis | 127 | Down | 0.631 | 0.748 |
| Notch Signaling | 31 | Down | 0.652 | 0.748 |
| Wnt-beta Catenin Signaling | 39 | Down | 0.653 | 0.748 |
| PI3K/AKT/mTOR Signaling | 93 | Up | 0.660 | 0.748 |
| G2-M Checkpoint | 170 | Up | 0.672 | 0.748 |
| Heme Metabolism | 184 | Up | 0.673 | 0.748 |
| Unfolded Protein Response | 102 | Down | 0.744 | 0.809 |
| Reactive Oxygen Species Pathway | 46 | Up | 0.786 | 0.836 |
| Pancreas Beta Cells | 37 | Up | 0.859 | 0.895 |
| Adipogenesis | 186 | Down | 0.895 | 0.913 |
| Protein Secretion | 89 | Down | 0.955 | 0.955 |

(d) CAMERA, Reactome, 20 sets with the smallest P (of 1817 tested)

| **Gene set** | **Genes** | **Direction** | **P** | **FDR** |
| --- | --- | --- | --- | --- |
| Respiratory Electron Transport R-HSA-611105 | 87 | Down | 1.8×10⁻¹⁴ | 3.2×10⁻¹¹ |
| Respiratory Electron Transport, ATP Synthesis By Chemiosmotic Coupling, Heat Production By Uncoupling Proteins R-HSA-163200 | 93 | Down | 1.3×10⁻¹² | 1.2×10⁻⁹ |
| Complex I Biogenesis R-HSA-6799198 | 49 | Down | 1.5×10⁻¹¹ | 8.9×10⁻⁹ |
| Citric Acid (TCA) Cycle And Respiratory Electron Transport R-HSA-1428517 | 141 | Down | 5.0×10⁻¹¹ | 2.3×10⁻⁸ |
| Mitochondrial Translation R-HSA-5368287 | 82 | Down | 1.8×10⁻⁹ | 5.1×10⁻⁷ |
| Translation R-HSA-72766 | 250 | Down | 2.1×10⁻⁹ | 5.1×10⁻⁷ |
| Mitochondrial Translation Termination R-HSA-5419276 | 76 | Down | 2.2×10⁻⁹ | 5.1×10⁻⁷ |
| Mitochondrial Translation Initiation R-HSA-5368286 | 76 | Down | 2.3×10⁻⁹ | 5.1×10⁻⁷ |
| Mitochondrial Translation Elongation R-HSA-5389840 | 76 | Down | 3.3×10⁻⁹ | 6.7×10⁻⁷ |
| Collagen Formation R-HSA-1474290 | 70 | Up | 1.5×10⁻⁸ | 2.7×10⁻⁶ |
| Mitochondrial Protein Import R-HSA-1268020 | 58 | Down | 2.1×10⁻⁸ | 3.4×10⁻⁶ |
| Immunoregulatory Interactions Between A Lymphoid And A non-Lymphoid Cell R-HSA-198933 | 116 | Up | 1.6×10⁻⁷ | 2.4×10⁻⁵ |
| Type I Hemidesmosome Assembly R-HSA-446107 | 4 | Up | 2.9×10⁻⁷ | 4.1×10⁻⁵ |
| Assembly Of Collagen Fibrils And Other Multimeric Structures R-HSA-2022090 | 45 | Up | 4.2×10⁻⁷ | 5.5×10⁻⁵ |
| Extracellular Matrix Organization R-HSA-1474244 | 257 | Up | 4.8×10⁻⁷ | 5.8×10⁻⁵ |
| Eicosanoids R-HSA-211979 | 11 | Up | 1.7×10⁻⁶ | 1.9×10⁻⁴ |
| Chemokine Receptors Bind Chemokines R-HSA-380108 | 53 | Up | 1.9×10⁻⁶ | 1.9×10⁻⁴ |
| Dectin-2 Family R-HSA-5621480 | 24 | Up | 1.9×10⁻⁶ | 1.9×10⁻⁴ |
| Interleukin-10 Signaling R-HSA-6783783 | 42 | Up | 2.4×10⁻⁶ | 2.3×10⁻⁴ |
| Interferon Gamma Signaling R-HSA-877300 | 83 | Up | 3.2×10⁻⁶ | 2.9×10⁻⁴ |

(e) Dong proteome concordance (joined n = 201)

| **Quantity** | **Value** |
| --- | --- |
| Positive-pole genes with a measured protein | 599 of 1,159 |
| Negative-pole genes with a measured protein | 1,053 of 1,946 |
| Protein-level proxy score, Pearson r with RC1_z | 0.792 |
| Per-protein correlations agreeing in sign with the RNA correlation | 92.7% |
| Median \|r\| of per-protein correlations | 0.277 |

#### Supplementary Table S21. Single-cell readouts (GSE138709): RC1 pole expression by cell group under inferCNV classification, coagulation source sets, and classification counts

(a) RC1 pole readouts by cell group: mean log-expression (detection rate). Per-cell set scores are in the deposited archive and are not interpreted.

| **Cell group** | **Cells** | **Median CNV score** | **Positive pole** | **Negative pole** |
| --- | --- | --- | --- | --- |
| Malignant epithelium (CNV-high) | 1,613 | 0.0159 | 0.196 (0.178) | 0.210 (0.209) |
| CNV-quiet epithelium, all | 11,675 | 0.0098 | 0.185 (0.192) | 0.217 (0.242) |
| CNV-quiet epithelium, adjacent tissue | 691 | 0.0086 | 0.119 (0.076) | 0.213 (0.138) |
| Hepatocyte | 1,140 | 0.0119 | 0.174 (0.105) | 0.167 (0.119) |
| Fibroblast/CAF | 533 | 0.0031 | 0.151 (0.141) | 0.191 (0.188) |
| Endothelial | 655 | 0.0041 | 0.167 (0.130) | 0.186 (0.159) |
| Myeloid | 4,956 | 0.0033 | 0.155 (0.114) | 0.147 (0.124) |
| T/NK | 11,059 | 0.0070 | 0.101 (0.058) | 0.139 (0.084) |
| B/plasma | 1,248 | 0.0043 | 0.106 (0.082) | 0.155 (0.117) |

(b) Hepatocyte-source coagulation set: mean log-expression (detection rate)

| **Cell group** | **Set** | **FGA** | **FGB** | **FGG** |
| --- | --- | --- | --- | --- |
| Malignant epithelium (CNV-high) | 0.137 (0.090) | 0.136 (0.094) | 0.039 (0.042) | 0.236 (0.135) |
| CNV-quiet epithelium, all | 0.263 (0.174) | 0.255 (0.198) | 0.053 (0.062) | 0.481 (0.262) |
| CNV-quiet epithelium, adjacent tissue | 0.558 (0.341) | 0.636 (0.402) | 0.188 (0.142) | 0.851 (0.479) |
| Hepatocyte | 1.176 (0.506) | 0.773 (0.403) | 1.384 (0.562) | 1.371 (0.554) |
| Fibroblast/CAF | 0.086 (0.104) | 0.055 (0.075) | 0.100 (0.120) | 0.104 (0.116) |
| Endothelial | 0.099 (0.097) | 0.057 (0.064) | 0.130 (0.122) | 0.111 (0.105) |
| Myeloid | 0.094 (0.111) | 0.088 (0.103) | 0.102 (0.117) | 0.093 (0.112) |
| T/NK | 0.055 (0.038) | 0.045 (0.031) | 0.064 (0.043) | 0.056 (0.040) |
| B/plasma | 0.108 (0.109) | 0.090 (0.094) | 0.126 (0.124) | 0.108 (0.109) |

(c) Tumour/stromal-source coagulation set: mean log-expression (detection rate)

| **Cell group** | **Set** | **F3** | **SERPINE1** | **PLAUR** |
| --- | --- | --- | --- | --- |
| Malignant epithelium (CNV-high) | 0.336 (0.322) | 0.281 (0.302) | 0.174 (0.205) | 0.553 (0.459) |
| CNV-quiet epithelium, all | 0.365 (0.376) | 0.254 (0.308) | 0.255 (0.312) | 0.586 (0.507) |
| CNV-quiet epithelium, adjacent tissue | 0.111 (0.077) | 0.127 (0.098) | 0.000 (0.000) | 0.206 (0.133) |
| Hepatocyte | 0.077 (0.071) | 0.021 (0.019) | 0.049 (0.048) | 0.160 (0.146) |
| Fibroblast/CAF | 0.352 (0.330) | 0.157 (0.193) | 0.412 (0.326) | 0.486 (0.469) |
| Endothelial | 0.214 (0.191) | 0.069 (0.081) | 0.127 (0.116) | 0.446 (0.377) |
| Myeloid | 0.639 (0.309) | 0.024 (0.026) | 0.018 (0.023) | 1.876 (0.877) |
| T/NK | 0.065 (0.046) | 0.002 (0.001) | 0.003 (0.003) | 0.191 (0.133) |
| B/plasma | 0.132 (0.110) | 0.008 (0.009) | 0.009 (0.014) | 0.380 (0.308) |

(d) Copy-number classification of epithelial cells by library tissue

| **Library tissue** | **CNV-quiet** | **Malignant (CNV-high)** |
| --- | --- | --- |
| Adjacent tissue | 691 | 37 |
| Tumour | 10,984 | 1,576 |

#### Supplementary Table S22. Increment tests: RC1 and the Tier-1 signatures beyond clinical covariates and genotype (FU, n = 238, 95 deaths)

(a) RC1_z: model fits (HR per SD of the frozen scale)

| **Model** | **n** | **Deaths** | **Terms** | **RC1_z HR [95% CI]** | **Wald P** |
| --- | --- | --- | --- | --- | --- |
| baseline: clinical(5) + RC1_z | 238 | 95 | 6 | 1.362 [1.057, 1.754] | 0.017 |
| Model A: clinical(5) + genotype(3) | 238 | 95 | 8 | — | — |
| Model B: clinical(5) + genotype(3) + RC1_z | 238 | 95 | 9 | 1.257 [0.932, 1.694] | 0.134 |
| triple-negative subgroup: clinical(5) + RC1_z | 131 | 45 | 6 | 1.443 [0.954, 2.182] | 0.082 |

(b) RC1_z: likelihood-ratio tests and attenuation

| **Test** | **χ²** | **df** | **P** |
| --- | --- | --- | --- |
| PRIMARY: RC1_z beyond clinical+genotype (B vs A) | 2.251 | 1 | 0.133 |
| attenuation of RC1_z log-HR, clinical-only -> Model B (%) | 26.0% | — | — |
| REVERSE: genotype block beyond clinical+RC1_z (B vs baseline) | 1.974 | 3 | 0.578 |

(c) Genotype terms within Model B

| **Term** | **HR [95% CI]** | **Wald P** |
| --- | --- | --- |
| KRAS altered | 1.446 [0.812, 2.575] | 0.211 |
| IDH1/2 altered | 0.844 [0.473, 1.507] | 0.567 |
| FGFR2 fusion | 0.909 [0.429, 1.923] | 0.802 |

(d) Signature-level increments beyond clinical covariates and genotype (n = 238, 95 deaths)

| **Signature** | **HR clinical only** | **HR Model B [95% CI]** | **LRT χ² (1 df)** | **P** | **Attenuation (%)** | **Reverse χ² (3 df)** | **Reverse P** |
| --- | --- | --- | --- | --- | --- | --- | --- |
| SIA2013 | 1.956 | 1.933 [1.482, 2.521] | 23.944 | 9.9×10⁻⁷ | 1.8 | 1.303 | 0.728 |
| ANDERSEN2012 | 1.736 | 1.749 [1.283, 2.383] | 12.692 | 3.7×10⁻⁴ | −1.3 | 0.381 | 0.944 |
| BUFFA | 1.684 | 1.629 [1.321, 2.009] | 19.569 | 9.7×10⁻⁶ | 6.4 | 4.220 | 0.239 |
| CIN70 | 1.401 | 1.443 [1.156, 1.801] | 10.768 | 0.001 | −8.8 | 6.917 | 0.075 |

(e) Decomposition block test (Model A = clinical + genotype + BUFFA + CIN70, 10 terms; Model B adds SIA2013 and ANDERSEN2012, 12 terms; 7.92 events per term)

| **Item** | **Statistic** | **P** | **HR [95% CI]** |
| --- | --- | --- | --- |
| {SIA2013, ANDERSEN2012} block beyond clinical+genotype+BUFFA+CIN70 (B vs A) | χ² = 6.923 (2 df) | 0.031 | — |
| SIA2013 within Model B | — | 0.056 | 1.495 [0.990, 2.256] |
| ANDERSEN2012 within Model B | — | 0.399 | 1.183 [0.801, 1.747] |

(f) TCGA-CHOL, descriptive only (RC1* transferred with frozen FU weights; no tests)

| **Group** | **n altered / in frame** | **Median RC1*, altered [IQR]** | **Median RC1*, unaltered** |
| --- | --- | --- | --- |
| KRAS altered | 2/35 | 1.785 [1.309, 2.260] | −0.058 |
| IDH1/2 altered | 7/35 | −1.086 [−1.173, 0.065] | 0.140 |
| FGFR2 fusion | 0/35 | not retrievable | — |
| KRAS or IDH1/2 altered | 9/35 | −0.058 [−1.138, 0.240] | 0.097 |

**Notes.** Model definitions. Clinical panel (5 terms): TNM stage (single ordinal term), log CA19-9 (z), vascular invasion (binary), adjuvant therapy (binary), tumour diameter (z). Genotype block (3 terms, binary): KRAS alteration, IDH1/2 alteration (either gene), FGFR2 fusion — definitions in Supplementary Methods. Model A = clinical (5) + genotype (3), 8 terms. Model B = Model A + RC1_z, 9 terms; 95 deaths, EPV 10.6. Primary test: 1-df likelihood-ratio test, Model B vs Model A. Attenuation: percentage change in the RC1_z log-HR from the clinical-only + RC1_z model (same 238 patients) to Model B. Reverse test: 3-df likelihood-ratio test of the genotype block beyond clinical + RC1_z. Triple-negative subgroup: patients with none of KRAS, IDH1/2 or FGFR2 alteration (n = 131, 45 deaths); clinical (5) + RC1_z model, EPV 7.5. Signature-level increments: for each signature, Model B adds that signature’s score (HR per SD of the score within the 238); attenuation is against the same signature’s clinical-only fit in the same 238. Decomposition block test: Model B has 12 terms on 95 deaths (EPV 7.92); the block result is precision-limited and neither signature is individually significant within Model B. TCGA-CHOL: RC1* transferred with FU-frozen weights; medians are descriptive only — no test was performed (n = 35). FGFR2 fusions were not retrievable for TCGA (0 in frame).

### Supplementary Methods — iCCA prognostic-signature benchmark

The following sections describe data processing, the analysis plan, additional analyses and reporting items.

#### 1. Data sources and processing by cohort

**Log-scale inputs to scoring.** Log2(TPM + 1) in FU; log2(RPKM + 1) in GSE107943; the deposited log-scale STAR TPM values in TCGA-CHOL; the deposited normalised log-scale intensities in E-MTAB-6389.

**GSE107943.** GEO series GSE107943 (Ahn et al., Hepatol Int 2019; "Integrative molecular and clinical analysis of intrahepatic cholangiocarcinoma reveals two prognostic subclasses") contains RNA-seq data from 30 iCCA tumours and matched adjacent-normal liver samples. We analysed only the 30 tumours. We used the deposited RPKM file (GSE107943_RPKM.txt.gz), retained the first row for duplicate gene symbols and calculated log2(RPKM + 1). Overall survival (survival(mo), months), vital status (death) and AJCC stage (stageajcc, mapped I = 1, II = 2, III = 3, IVA = 4, IVB = 5) were obtained from the GEO series-matrix sample characteristics. All three fields were complete for the 30 tumours (17 deaths). The reduced model included the signature, stage (ordinal), PANMAC and ESTIMATE stromal and immune scores.

**TCGA-CHOL.** We used the deposited log-scale STAR TPM matrix from the UCSC Xena GDC hub (TCGA-CHOL.star_tpm.tsv.gz), survival data from the TCGA clinical data resource (TCGA-CDR; Xena survival hub file CHOL_survival.txt) and stage and histology from the TCGA clinical matrix. Pathologic stage was mapped I = 1, II = 2, III = 3 and IV (any subletter) = 4; no stage was missing. We mapped Ensembl identifiers to gene symbols using GENCODE v36 (the GDC STAR reference) and averaged rows sharing a gene symbol on the log scale. We analysed 35 rather than the 36 cases anticipated in the plan because one CDR case (TCGA-W5-AA2R) had no deposited expression column.

**E-MTAB-6389.** The deposited processed matrix contains log-scale intensities at the probeset level (HTA 2.0 PSR identifiers), rather than transcript-cluster level. We used the GEO platform table GPL17585, corresponding to the array design (A-GEOD-17585) referenced in the cohort's SDRF. We retained only probesets with a single gene symbol and calculated each gene's mean log-intensity across its probesets. We did not examine sensitivity to transcript-cluster summarisation. Stage was not deposited; the reduced model therefore included content covariates only. Unlike FU, which consists of iCCA, E-MTAB-6389 includes 76 cases: 71 cholangiocarcinomas, 4 hepatocholangiocarcinomas and 1 mixed tumour.

**GSE244807 processing (post hoc layer).** We used the deposited kallisto gene-abundance matrix (TPM scale), mapped Ensembl identifiers to symbols using GENCODE v36 as for TCGA-CHOL, and averaged duplicate symbols on the log2(TPM + 1) scale. Coverage was 5/5 genes for PANMAC, 136/141 for ESTIMATE stromal and 140/141 for ESTIMATE immune. We applied no FFPE-specific correction, consistent with the processing of the other cohorts.

**ESTIMATE values.** For FU we used regenerated ESTIMATE scores (ssGSEA, α = 0.25, official ESTIMATE gene sets), as documented in the deposited archive. For the external cohorts we used the pre-check's ssGSEA implementation (α = 0.25, official sets, raw-symbol presence).

**FU clinical panel (Dong et al. [5], deposited clinical table).** We used the clinical covariates as deposited by Dong et al.: TNM stage (single ordinal term), preoperative serum CA19-9 (U/mL; log CA19-9), vascular invasion (binary), adjuvant therapy (binary) and tumour diameter (cm). The extended model additionally included intrahepatic metastasis, regional lymph-node metastasis, HBsAg (1 = positive, 0 = negative) and liver cirrhosis, all binary as deposited. Overall survival was recorded in days. Neither TNM edition nor CA19-9 assay platform was specified in the deposited documentation (REMARK checklist). CA19-9 is uninformative in Lewis-negative non-secretors and is affected by cholestasis. Secretor status was unavailable, and we did not include bilirubin in any model.

**Cohort follow-up.** We calculated median follow-up by the reverse Kaplan–Meier method and median overall survival from the deposited survival fields (source: remark_followup_2026-11-29.csv):

| **Cohort** | **n** | **Deaths** | **Median follow-up (months)** | **Median overall survival (months)** |
| --- | --- | --- | --- | --- |
| FU | 244 | 99 | 32.4 | 38.8 |
| GSE107943 | 30 | 17 | 36.7 | 28.4 |
| TCGA-CHOL | 35 | 18 | 38.7 | 30.4 |
| E-MTAB-6389 | 76 | 51 | 82.0 | 37.0 |
| GSE244807 | 246 | 181 | 73.0 | 19.0 |

#### 2. Reproduction checks

We reproduced the following results before proceeding with the analyses. (i) The FU LING249 and PANMAC z-mean scores agreed with the locked pre-check foundation file to ≤ 7 × 10⁻¹⁶. (ii) The GSE107943 LING249 reduced fit reproduced the pre-check result (HR 0.392 [0.162, 0.951], P = 0.038). (iii) The null pipeline reproduced the Step-4 LING249 primary z. (iv) We verified SHA-256 hashes for all 13 frozen gene lists against the freeze record and confirmed coverage against the locked table (all 13 matched; lowest LING249 214/249 = 85.9%). (v) In the post hoc analyses, we reproduced apparent ΔC and the earlier SIA2013 + ANDERSEN2012 joint model to < 10⁻⁶, and refitted all eight bidirectional LRTs to < 10⁻⁹ before further computation.

#### 3. Coverage rule (full text)

The coverage rule was fixed before the benchmark: for each signature, we divided the number of alias-resolved genes detected in FU by the number of published genes. We would have scored and reported signatures with coverage below 50%, but excluded them from the BH family and from eligibility for Tiers 1 and 2. All 13 signatures met this threshold (lowest, LING249, 214/249 = 85.9%).

#### 3A. Family eligibility criteria (SAP v0.2 §3.1, verbatim) and the classifier screening table

The eligibility criteria below are reproduced verbatim from SAP v0.2 §3.1:

#### 3.1 Eligibility criteria (mechanical; applied to the scan)

A signature enters the primary family iff ALL hold: (a) published before this plan's lock date, in a peer-reviewed journal or as a curated set in a recognised database (e.g. MSigDB); (b) developed as a prognostic/risk instrument for iCCA or CCA, OR an established pan-cancer score with documented prognostic use in ≥ 2 tumour types; (c) its complete gene list is extractable VERBATIM from the publication, its supplement, or the curated database record — no author contact, no re-derivation, no reconstruction from figures; (d) it is expressible as one continuous score from bulk expression under Section 2 (subtype classifiers requiring a trained assignment model are excluded and listed in §3.4); (e) ≥ 2 genes; (f) for the post-2020 data-mined genre (signatures fitted by Cox/LASSO screens on TCGA/GEO cohorts): at most one representative per biological theme, chosen by complete formula printed in the article text, then earliest publication (cap reviewable only by amendment BEFORE the freeze).

Criterion (f) applies to the post-2020 data-mined signatures as a group, restricting inclusion to one representative per biological theme, rather than specifying a property of each signature as in (a)–(e).

**The LING249 exception.** LING249 does not satisfy criterion (b): it was derived from human liver single-cell data in non-tumour tissue, not developed as a prognostic or risk instrument for iCCA or CCA, and it is not an established pan-cancer score. It was included as a declared exception — the incumbent row, retained with the prior look at its result declared before the lock — and not under criteria (a)–(f). The SAP's own language (§0) is: "The Ling row is retained in the family with this asymmetry declared; it is neither hidden nor privileged — it receives no separate hypothesis, no separate α, and no exemption from the family-wise correction." (The SAP's phrase "family-wise correction" is quoted as written; the manuscript's own wording is that of the main text, where the correction is described as Benjamini–Hochberg.) The full prior-looks statement is in §5 below.

**Classifier screening table.** We screened five further published iCCA classifiers against §3.1: three were excluded when the plan was finalised, and two were assessed subsequently using the same criteria.

| **Classifier** | **Publication** | **What it is** | **Verdict against §3.1** | **Label** |
| --- | --- | --- | --- | --- |
| Oishi et al. stem-like subgroup | Hepatology 2012;56(5):1792–1803. doi:10.1002/hep.25890 | Two transcriptomic subgroups of iCCA from expression clustering; the poor-prognosis subgroup shows hepatic stem-like traits (miR-200c loss, EMT) | Fails (c) and (d), per SAP §3.4 verbatim: "Clustering-derived classes; no published scoreable list." | Excluded at lock under SAP v0.2 §3.4 |
| Jusakul et al. integrative clusters 1–4 | Cancer Discov 2017;7(10):1116–1135. doi:10.1158/2159-8290.CD-17-0368 | Whole-genome/methylome integrative clusters of CCA (fluke-positive vs -negative biology; ERBB2 amplification, IDH/BAP1, FGFR/PRB alterations) | Fails (d) and (c), per SAP §3.4: "Mutation/methylation-based classes, not expression scores." | Excluded at lock under SAP v0.2 §3.4 |
| Martin-Serrano et al. STIM classes | Gut 2023;72(4):736–748. doi:10.1136/gutjnl-2021-326514 | Five tumour-microenvironment classes (immune classical, inflammatory stroma, desert-like, hepatic stem-like, tumour classical) from virtual deconvolution of ~900 iCCAs; prognostic | Fails (d), per SAP §3.4 verbatim: "Five-class classifier requiring the published model — fails 3.1(d)." (These are also the five transcriptomic classes that the GSE244807 source publication predicts from histology.) | Excluded at lock under SAP v0.2 §3.4 |
| Chaisaingmongkol et al. molecular subtypes (incl. ICC cluster C1) | Cancer Cell 2017;32(1):57–70.e3. doi:10.1016/j.ccell.2017.05.009 | Integrative genomic/transcriptomic/metabolomic clustering of 199 Thai liver-fluke-associated liver cancers (TIGER-LC), yielding common HCC/ICC subtypes; ICC C1 (mitotic-checkpoint anomalies, PLK1/ECT2) carries poor prognosis | Fails (c) and (d): the classes are a multi-omics clustering solution, not a verbatim gene list expressible as one continuous bulk-expression score. Not addressed in SAP §3.4. | Assessed after the lock under the original eligibility criteria |
| Nakamura et al. genomic clusters | Nat Genet 2015;47(9):1003–1010. doi:10.1038/ng.3375 | Four molecular clusters of biliary tract cancer (160 Japanese cases) defined by mutations and copy-number alterations (incl. IDH1/2, FGFR2, KRAS, chromatin modifiers), with prognostic differences | Fails (d) and (c): classes are defined by genomic alterations, not by an expression score; no verbatim expression gene list constitutes the classifier. (The cohort also appears in the post hoc cohort search log as controlled-access, EGA EGAS00001000950 — a cohort-level, not classifier-level, record.) | Assessed after the lock under the original eligibility criteria |

We did not add any member to the frozen family. This screening involved literature review only, without scoring or fitting. SAP v0.2 §3.4 also records exclusions on the same basis for the subtypes of Job et al. and Dong S1–S4 subgroups.

**Dong S1–S4 subgroup associations.** Among 201 patients (80 deaths), we compared the clinical model with and without the S1–S4 block. Adjusted HRs relative to S1 were 0.94 [0.53, 1.66] for S2, 0.91 [0.45, 1.84] for S3 and 0.51 [0.24, 1.05] for S4 (LRT, 3 df, P = 0.214). The subgroups were derived in this same cohort, and their apparent prognostic separation may be optimistic. The intervals were wide; for example, the S4 point estimate was protective, although the interval included 1. The purpose of this analysis was to assess signature associations after adjustment for S1–S4, not to compare their predictive performance. Supplementary Table S10 shows the distribution of stage and CA19-9 by subgroup.

#### 4. ESTIMATE matched-null details

We scored matched random sets for the two ESTIMATE signatures using the common z-mean rule because these sets have no corresponding ESTIMATE algorithm. The observed statistic was the primary-model |z| for each ESTIMATE score. The percentiles (≈5 and ≈4.4) therefore compare different scoring methods and are approximate. Neither signature met the other criteria, so this approximation did not affect tier assignment; it would require closer examination if a signature were near the null threshold.

#### 5. Full prior-looks statement — the Ling signature

We had tested the Ling 249-gene SAMac signature in this cohort before finalising the benchmark family: under the content-adjusted model used there, the FU hazard ratio was 1.084 (95% CI 0.834–1.409; P = 0.547), and the GSE107943 reduced-model HR was 0.392, in the opposite direction. We retained the Ling signature and documented this prior analysis; it received no separate hypothesis, no separate α and no exemption from the Benjamini–Hochberg correction, which controls the false discovery rate across the family. No other signature had been scored against overall survival under this plan before the lock. Under the benchmark's primary model the Ling result is HR 1.022 [0.823, 1.268], P = 0.847, ΔC = +0.0003, matched-null 13th percentile (empirical p = 0.870); under the secondary model — exactly the pre-check's model B — it reproduces the pre-check's locked result (HR 1.084 [0.834, 1.409], P = 0.547). The direction differed among external cohorts: GSE107943 0.392, TCGA-CHOL 0.820, E-MTAB-6389 2.161.

#### 6. Family provenance — the IRG5 exclusion and the IMM10 succession

We excluded the immune-related five-gene signature IRG5 under the eligibility rule requiring peer-reviewed full text: we found only an ASCO meeting abstract (Journal of Clinical Oncology 2020;38:e15587) and Research Square preprints. The other immune-theme candidate, IMM10, met all criteria, including a complete formula in the article text (§3.3 of the source paper). We therefore retained IMM10 instead of IRG5, keeping the family at 13 signatures. We harmonised symbols using only the dated HGNC alias map recorded at the freeze. CIN70's CDC2 maps to CDK1; the frozen CIN70 list contains the 68 symbols recovered from the source supplement (published list size, 70). The SIA2013 derivation series (Sia et al.; GSE32225/GSE33327) is distinct from GSE107943, TCGA-CHOL and E-MTAB-6389. The frozen record labels SIA2013 as independent of all cohorts analysed here.

#### 7. Matched-null construction

For each signature we generated 1,000 random sets of the published list size, matching the expression-decile profile of its present genes using the largest-remainder method (for CIN70, 70 genes with the profile of the 68 recovered). We sampled without replacement from the 20,171 unique gene symbols in FU, stratified by expression decile (seed 20261128 per signature; checkpoints per signature). Empirical P = (r + 1)/(n + 1), with n = 1,000; zero exceedances are reported as P ≤ 0.001, the resolution limit.

#### 8. RMST fallback implementation

We implemented the RMST analysis specified in the pre-check's §8 (score halves at the median, τ = 3 years, 2,000 bootstrap resamples, seed 20261128). Only FERRO3 in the primary model required this analysis; none of the secondary models failed the signature-level proportional-hazards test. The global Schoenfeld P ranged from 0.003 to 0.082 across the 13 primary models, and the adjuvant-therapy term had P < 0.05 in all 13 primary models, including all four Tier-1 models, so that term's hazard ratio is a time-averaged effect; in the sensitivity omitting adjuvant therapy (P′; Supplementary Table S11) the Tier-1 estimates were materially unchanged. At τ = 3 years, 51 of 244 patients remained at risk; median follow-up was 32.4 months.

#### 9. Post hoc cohort search record

After completing the benchmark, we searched GEO, ArrayExpress/BioStudies and the published literature (including the supplementary data of Jusakul et al. 2017 and recent Japanese, Korean and proteogenomic iCCA cohorts) for additional independent iCCA cohorts with overall survival that the benchmark had not used. Screening criteria, applied per candidate with each decision logged: (i) iCCA, or cholangiocarcinoma with a separable iCCA subset; (ii) overall-survival data available; (iii) independent of FU, GSE107943, TCGA-CHOL and E-MTAB-6389; (iv) not a derivation cohort of any of the 13 signatures. The full log, with flow counts and per-candidate reasons, is in notes/COHORT_SEARCH_LOG_2026-11-28.md. We identified seven candidates and could verify the deposited overall-survival fields only for GSE244807. We documented the planned post hoc analysis separately before proceeding. The other candidates and their blocking reasons (survival in the paper only, controlled access, mixed CCA without a separable subset, very small deposited subsets) are listed in the search log.

#### 10. Overlap audit — E-MTAB-6389 and GSE244807

We examined both French series for shared patients. Fields checked in the two deposits: sample identifiers (E-MTAB-6389 uses ICC### identifiers; GSE244807 uses CK###); centre / source-institution fields (neither deposit carries one); enrolment-year or sampling-date fields (neither deposit carries one); and the institutional provenance of the two source publications (E-MTAB-6389: the CIT — Ligue Nationale Contre le Cancer — series published from Paul-Brousse Hospital, Villejuif, INSERM U1193; GSE244807: Beaujon Hospital, Clichy, INSERM U1149). The deposits share **no linkage key**, so per-patient linkage from deposited fields is impossible. The series originated at different hospitals, but the CIT programme collected tumours across French centres, so Beaujon-sourced tumours inside the CIT series cannot be excluded. **Conclusion: patient overlap between E-MTAB-6389 and GSE244807 cannot be resolved from deposited fields.** We therefore treat the two French cohorts as potentially non-independent and count evidence from GSE107943, TCGA-CHOL and one of the two French cohorts, not four independent external confirmations.

#### 11. Post hoc analyses and subgroup assignments

Post hoc analyses were exploratory and did not change SAP v0.2 or the prespecified evidence tiers. We documented the analyses before computation except for the initial SIA2013–ANDERSEN2012 fit described in §13. The full analysis record accompanies the benchmark code.

**S1–S4 label source.** We obtained the Dong et al. proteomic subgroup assignments from supplementary file mmc6.xlsx (Table S5), sheet "S5E.ssGSEA results", column Protein subgroup, keyed by Patient_ID (archived at the project root beside mmc2.xlsx). Assignments were identical across the sheet's three omics blocks. Of 214 patients with assignments, 201 were in the 244-patient analysis set (S1 39, S2 56, S3 41, S4 65; 80 deaths).

#### 12. Sign-matched correlation analysis

We could not include meta-PCNA because its published gene list could not be obtained verbatim; we did not reconstruct the list.

For the random-set correlation null, we matched +/− designations to each mimicked signature's FU-measurable sign counts (SIA2013 340 positive / 167 negative of 507; ANDERSEN2012 173/60 of 233; BUFFA 49/0 of 49 and CIN70 68/0 of 68, all-positive as frozen), because the Tier-1 scores are signed averages. Its output is Supplementary Table S16(a). The tier-null sign-matched sensitivity (main-text Methods) used a different convention: sign designations assigned in each signature's FU-measurable sign proportions, scaled to the published set size (364 positive and 179 negative designations in the 543-gene sets; the published list itself carries 359 positive and 184 negative signs).

We assessed the distribution of TNM stage and log CA19-9 across the S1–S4 subgroups descriptively, without using outcome data (Supplementary Table S10).

#### 13. Extended methods detail

The following passages give methods detail summarised in the main text.

**Analysis-record identifiers (main-text Methods, 'Study design').** The analysis plan (benchmark SAP v0.2) was finalised before the benchmark (SAP SHA-256 99a288eef1560c6d07b1f4744309b310fd85aaa22680792910dc44cc6f7590f0) and remained unchanged. Analyses used lifelines 0.30.3.

**Cohorts not used (main-text Methods, 'Cohorts').** We did not use GSE26566 or GSE89749 as validation cohorts because their deposited metadata contain no overall-survival fields.

**Cohort flow detail (main-text Methods, 'Cohorts').** We analysed 244 patients (99 deaths) from 255 deposited RNA-sequencing cases. Clinical covariates were complete; we neither excluded covariates nor imputed values.

**Frozen lists (main-text Methods, 'Signature family and provenance').** We extracted each gene list verbatim from its source and froze it with the source, per-gene sign, published weight where available and SHA-256 before computing scores.

**Scoring detail 1 (main-text Methods, 'Scoring').** We did not import published coefficient magnitudes into the primary score because the weights depend on the original platform.

**Scoring detail 2 (main-text Methods, 'Scoring').** We did not compare raw scores across cohorts; we report hazard ratios per within-cohort SD.

**Scoring detail 3 (main-text Methods, 'Scoring').** For signatures with a complete published formula (GEP18, FERRO3, IMM10 and, in geometric-mean form, CYT), we fitted the published-formula score in the same models as a prespecified sensitivity analysis. No primary claim relies on these fits.

**Validation counting (main-text Methods, 'Models and estimands').** We counted a cohort as validation for a signature only if it was independent of the signature's derivation. Other fits are labelled “derivation-cohort fit (not validation)” and do not contribute to the tier rule.

**Reduced models (main-text Methods, 'Models and estimands').** We fitted reduced models in the external cohorts because they lacked the FU clinical panel. Models included the signature, stage where available and content covariates; where stage was unavailable, we used content covariates alone.

**RMST detail (main-text Methods, 'Models and estimands').** For a signature that failed proportional hazards, the primary estimand switched to the restricted mean survival time (RMST) difference at τ = 3 years between score halves (2,000 bootstrap resamples, seed 20261128).

**ESTIMATE matched nulls (main-text Methods, 'Multiplicity, matched nulls and proliferation').** For the two ESTIMATE signatures, null sets were scored by the common z-mean rule, so their null percentiles are approximate (Supplementary Methods).

**Proliferation annotations (main-text Methods, 'Multiplicity, matched nulls and proliferation').** Because random gene sets can appear prognostic by carrying proliferation signal (Venet et al. [4]), two proliferation annotations were pre-specified: the Spearman correlation of each signature's FU score with the CIN70 score (Supplementary Table S14), and a sensitivity model — the primary model plus the CIN70 score. CIN70 is both a family member and the adjustment covariate, so no +CIN70 sensitivity exists for CIN70 itself.

**Coverage rule application (main-text Methods, 'Evidence tiers').** A signature with FU coverage below 50% would have been excluded from the BH family and could not have been Tier 1 or Tier 2; none fell below 50% (lowest, LING249, 214/249 = 85.9%), so the BH family comprised all 13, and a signature with no independent external cohort could not be Tier 1 by construction.

**Time-dependent AUC implementation check (main-text Methods, 'Post hoc analyses').** We compared our implementation of the Uno estimator with the reference implementation in R (timeROC 0.4.1; Blanche et al., Stat Med 2013) on identical inputs. All ten model–horizon values agreed to within 6.5×10⁻⁵.

**Time-dependent AUC results (main-text Results).** We obtained cumulative/dynamic AUCs (Uno et al., J Am Stat Assoc 2007; IPCW) of 0.814 at 1 year and 0.806 at 3 years for the clinical model. Adding a Tier-1 signature increased the apparent AUC to 0.822–0.839 and 0.818–0.838, respectively (SIA2013 highest at both horizons). We could not estimate the AUC at 5 years.

**First-fitted pair (main-text Methods, 'Post hoc analyses').** The initial fit of SIA2013 with ANDERSEN2012 preceded documentation of this analysis family and is reported as exploratory.

**Subgroup-analysis detail (main-text Methods, 'Post hoc analyses').** We compared the 43 unassigned and 201 assigned patients by stage, CA19-9 and event rate (Supplementary Table S8), and summarised each Tier-1 score across subgroups using descriptive Kruskal–Wallis tests (Supplementary Table S9, Supplementary Figure S1).

**Extended-model composition (main-text Methods, 'Post hoc analyses').** We extended the primary clinical model with intrahepatic metastasis, regional lymph-node metastasis, HBsAg status and liver cirrhosis (all complete in the 244 patients). Resection margin and tumour count were unavailable. We also refitted all 13 signatures with the primary model excluding adjuvant therapy (P′).

**RMST sensitivity (main-text Methods, 'Models and estimands').**  For signatures requiring RMST analysis, we report the Cox HR separately as a secondary estimate. For FERRO3, the BH input is an unadjusted, median-dichotomised RMST contrast (percentile-bootstrap P), unlike the other 12 adjusted continuous Cox Wald P values. An adjusted continuous-score RMST sensitivity (jackknife pseudo-observations) gave −38.1 days per SD (95% CI −77.8 to +1.7; P = 0.061); the unadjusted continuous Cox P was 0.108; FERRO3 is below the tier null threshold (91st percentile) under either estimand.

**Sign-matched matched null (main-text Methods, 'Multiplicity, matched nulls and proliferation').**  We documented a sign-matched sensitivity before computation and rescored the matched nulls with +/− designations assigned in each signature's FU-measurable sign proportions, scaled to the published set size (364 positive and 179 negative designations in the 543-gene sets; the published list itself carries 359 positive and 184 negative signs): SIA2013 and ANDERSEN2012 remained at percentile 100.0 (observed |z| 5.22 and 4.15; sign-matched null 95th percentiles 1.76 and 2.04), and no signature's tier condition changed. For BUFFA and CIN70 the frozen lists are all-positive, so signed and unsigned scoring coincide for them; all four Tier-1 null conditions therefore stand under the sign-matched null. The correlation null (Supplementary Methods §12) instead matched the FU-measurable sign counts (340 positive and 167 negative for SIA2013).

#### 14. Shared component, enrichment, single-cell and genotype analyses (post hoc)

The residual-component, enrichment, single-cell and genotype analyses were exploratory and documented before computation. All P values are nominal.

##### RC1 construction and frozen transfer

We constructed the shared residual component (RC1) in FU (n = 244). We recomputed signature scores from the deposited FU TPM matrix as log2(TPM + 1) in float64 and scored by the frozen signed z-mean rule (each gene z-standardised across samples; the Winter hypoxia index was the unsigned z-mean over the 89 of its 95 genes present). We residualised SIA2013 and ANDERSEN2012 separately by ordinary least squares on the BUFFA hypoxia score, the CIN70 proliferation score and the Winter hypoxia score (the three together accounted for R² = 0.526 of SIA2013 and R² = 0.283 of ANDERSEN2012). We standardised the two residuals (Pearson r = 0.645) and defined RC1 as their first principal component (loadings 0.7071 and 0.7071; 82.2% of the pair's variance; correlation 0.907 with each residual), standardised to RC1_z. Gene-level correlates of RC1_z are the Pearson correlations of each gene's log2(TPM + 1) expression with RC1_z across the 244 tumours, with Benjamini–Hochberg q values; the registered pole sets (|r| ≥ 0.30 and q < 0.05) comprised 1,159 positive and 1,946 negative genes (Supplementary Table S20).

For the external cohort analyses, we transferred the frozen FU coefficients and loadings without refitting. The registered transfer constants were: residual regression coefficients (intercept, BUFFA, CIN70, Winter) of (0, 0.0974493915, 0.0313517377, 0.1302774219) for SIA2013 and (0, −0.2983401997, 0.0466883706, 0.9602661403) for ANDERSEN2012; residual standard deviations 0.1052587729 (SIA2013) and 0.4509080798 (ANDERSEN2012); residual means 0; and PC1 loadings 0.7071067812 and 0.7071067812. In each external cohort we calculated the four scores using the frozen scoring rule, formed residuals using these constants and calculated RC1* as the loading-weighted sum of the standardised residuals. We fitted Cox models using RC1* per within-cohort standard deviation. Applied within FU, the frozen pipeline reproduces RC1_z with maximum absolute difference 3.3×10⁻¹⁰.

##### De-circularised enrichment (CAMERA)

We tested enrichment of the RC1_z-correlated transcriptome with CAMERA (limma 3.66.0, R 4.5.3) after removing every gene belonging to either source signature: all 727 FU-resolved SIA2013 ∪ ANDERSEN2012 genes (507 and 233 genes resolved in FU, respectively; overlap 13) were removed from the FU log2(TPM + 1) matrix (20,171 → 19,444 genes) and therefore from every gene set and from the background. We ran CAMERA with design ~ RC1_z (contrast on RC1_z) and the inter-gene correlation estimated by the method (limma default), against the MSigDB Hallmark (50 sets) and Reactome collections as deposited in the project. P values are two-sided; false discovery rates are Benjamini–Hochberg within each library (Supplementary Table S20).

##### Single-cell copy-number classification (inferCNV)

We classified cells by inferred copy-number changes in the GSE138709 single-cell object (32,879 cells after quality control; broad cell types as defined there), using infercnvpy 0.6.1. Gene positions were obtained from Ensembl BioMart by gene symbol (14,242 of 19,813 genes positioned). The reference consisted of all non-epithelial, non-hepatocyte broad types (T/NK, B/plasma, myeloid, endothelial and fibroblast/CAF cells). We ran inferCNV with window size 100 genes and step 10; the remaining settings were the package defaults of the executed call, which exclude chromosomes X and Y. Each cell's CNV score was the mean absolute windowed CNV value. An epithelial cell was classified as malignant (CNV-high) if its CNV score exceeded the 95th percentile of the CNV scores of adjacent-library epithelial cells (threshold 0.0141), and as CNV-quiet otherwise; this classified 1,576 of 12,560 tumour-library epithelial cells as CNV-high, together with 37 of 728 adjacent-library epithelial cells (the expected upper tail by construction). Pole and coagulation-set readouts by the resulting groups are given in Supplementary Table S21.

##### Mutation and fusion definitions (FU)

We restricted genotype analyses to the 238 of the 244 FU patients recorded as whole-exome-sequenced (WES_seq = "Yes") in the Dong et al. Table S1A. We obtained calls from the Dong et al. supplementary workbook (Table S1B, WES mutations; Table S1H, FGFR2 and kinase fusions). A patient was counted as altered for KRAS, IDH1 or IDH2 if the workbook contained at least one call in that gene whose annotated consequence was not "synonymous_variant"; the combined IDH1/2 variable indicates alteration of either gene. A patient was counted as FGFR2-fusion-positive if FGFR2 appeared as either partner in a Table S1H fusion call. Alteration counts among the 238 tested patients were: KRAS 41, IDH1 30, IDH2 11, IDH1/2 combined 41, FGFR2 fusion 28.

#### REMARK checklist — iCCA prognostic-signature benchmark

Mapping of the REMARK reporting items (McShane LM, Altman DG, Sauerbrei W, et al. Reporting recommendations for tumor marker prognostic studies (REMARK). J Natl Cancer Inst. 2005;97(16):1180–1184) to their locations in the manuscript and its supplementary package. Items that could not be sourced from Dong et al. [5] or the deposited data documentation in the project are marked **not reported — flagged** for the authors.

| **#** | **REMARK item** | **Location / status** |
| --- | --- | --- |
| 1 | Title identifies the study as a prognostic marker study | Title ("Biological convergence of prognostic gene-expression signatures in intrahepatic cholangiocarcinoma") and Abstract |
| 2 | Structured abstract with objectives, methods, results | Abstract (Background & Aims / Methods / Results / Conclusions) |
| 3 | Introduction: background and objectives | Introduction |
| 4 | Patients: source of data, eligibility, enrolment | Methods, "Cohorts" (FU = Dong et al. [5] resected iCCA series; external public cohorts); Supplementary Methods §1 (data routes per cohort). Eligibility criteria and enrolment period are not in the deposited data — not reported. |
| 5 | Treatment received by patients | Adjuvant therapy is a deposited covariate of the FU primary model (Methods, "Models and estimands"). Detail beyond the deposited binary field is **not reported — flagged** (not in the deposited documentation) |
| 6 | Specimen characteristics and assay methods | Scoring is computational (one z-mean rule; ESTIMATE exception), Methods, "Scoring"; cohort platforms in Supplementary Methods §1 (incl. FFPE origin of GSE244807) |
| 7 | Study design: endpoint, follow-up period | Endpoint (overall survival) in Methods, "Cohorts"; median follow-up (reverse Kaplan–Meier) 32.4 months in FU in Methods, "Cohorts"; all cohorts' median follow-up and median OS in Supplementary Methods §1 (cohort follow-up table). The overall-survival time origin is not recoverable from the deposited data — not reported. |
| 8 | Candidate variables and model-building methods | Methods, "Models and estimands" (primary, secondary S−E variant, extended models); per-covariate definitions of the FU clinical panel in Supplementary Methods §1 |
| 9 | CA19-9 measurement: units and assay | Units (U/mL) from Dong et al.'s deposited clinical table, stated in Supplementary Methods §1. Assay platform is **not reported — flagged** (not stated in the deposited documentation; author to confirm) |
| 10 | TNM staging system / edition | TNM stage entered as a single ordinal term as deposited (Methods). The deposited documentation does not state a TNM edition — **not reported — flagged** (author to confirm; no edition is asserted anywhere in the manuscript) |
| 11 | Statistical methods: assumptions, model checking | Proportional hazards checked with Schoenfeld residuals, with the pre-specified RMST fallback (Methods, "Models and estimands"); the three statistics governing an RMST-primary row are stated explicitly (Methods) |
| 12 | Multiplicity handling | Benjamini–Hochberg across the 13-test primary family (Methods, "Multiplicity, matched nulls and proliferation"); Holm for the GSE244807 Tier-1 consistency test; post hoc P values nominal and labelled hypothesis-generating |
| 13 | Missing data handling | FU clinical covariates complete — no covariate dropped, no imputation (Methods, "Cohorts") |
| 14 | Patient flow | Supplementary Figure S2 (deposited data to analysis sets, all five cohorts); analysis sets stated in Results |
| 15 | Baseline demographics and clinical characteristics | Supplementary Table S1 (FU cohort; age and sex from the deposited sample covariates). Enrolment period is not in the deposited data — not reported. |
| 16 | Marker distribution; relation to standard prognostic variables | Table 1 and Supplementary Table S14 (CIN70 correlations, +CIN70 sensitivity); Supplementary Tables S16 and S17 (correlation nulls; purity/hepatocyte and hypoxia adjustment) |
| 17 | Univariable and multivariable analyses | Primary estimand = signature beyond the clinical-only model (Table 1); joint and block analyses in Supplementary Table S18 |
| 18 | Model performance / incremental value | ΔC with B = 1,000 optimism correction (Table 1; Figure 2B; Supplementary Table S7); time-dependent AUC in Results and Supplementary Methods; Monte Carlo SE note in Supplementary Table S14 |
| 19 | Validation in independent data | Three external cohorts plus the GSE244807 consistency layer, each annotated for derivation overlap (Table 1; Figure 1; Supplementary Tables S12 and S14); derivation-cohort fits never counted as validation |
| 20 | Limitations and interpretation | Discussion (incl. winner's-curse statement on the four selected signatures) and Limitations |
| 21 | Data and code availability | End matter, "Data and code availability" — public accessions listed; code/analysis-record DOI |
